# Opposing opioid actions in parallel brainstem circuits dissociate analgesia and reinforcement

**DOI:** 10.64898/2026.12.06.771750

**Authors:** Hyun Jin Kim, Gyeong Hee Pyeon, Sukjae J. Kang, Mao Ye, Robin Polt, John M. Streicher, Sung Han

## Abstract

Opioids relieve severe pain, but their reinforcing effects contribute to the risk of addiction. How the same μ-opioid receptor mediates both effects remains unclear. Here we identify two excitatory pathways in the mouse lateral parabrachial nucleus (PBL) that respond oppositely to morphine. Morphine relieves pain by inhibiting a pain-promoting *Oprm1*^PBel→CeA^ pathway. In parallel, it activates *Oprm1*^PBdl→VTA^ pathway that promotes mesolimbic dopamine release and drives reinforcement. This unexpected activation has a cell-autonomous component involving functional interaction between μ- and δ-opioid receptors. Targeting this interaction in the PBL reduced opioid reinforcement and seeking while preserving analgesia. These findings suggest that opioids’ opposing actions in parallel parabrachial *Oprm1*-expressing pathways define opioid analgesia and reinforcement suggesting the strategy for treating pain while reducing the risk of addiction.

## Introduction

Opioids remain among the most effective treatments for severe pain, yet their clinical use is limited by the risk of misuse and addiction (*1, 2*). Opioid analgesia and reinforcement both depend on μ-opioid receptors (MORs), which typically inhibit neuronal activity through Gi/o-coupled signaling (*3–8*). Opioid-induced dopamine neuron activation has classically been explained by MOR-mediated suppression of GABAergic inputs to the ventral tegmental area (VTA) (*9–13*). However, blocking glutamatergic transmission in the VTA prevents morphine-induced dopamine neuron excitation, but the source of the required excitatory input remains unidentified (*10*). Moreover, deleting MORs from Vglut2-expressing neurons abolishes morphine-induced hyperlocomotion, whereas deletion from Vgat-expressing neurons produces only a partial reduction (*14*). These findings establish an important contribution of MOR-expressing glutamatergic neurons to opioid-induced behavioral activation, but leave unresolved which circuits mediate reinforcement and how opioid action on these neurons recruits dopamine signaling.

The lateral parabrachial nucleus (PBL) integrates pain signals and receives input from ventral prefrontal neurons that regulate opioid reward (*15*). It integrates ascending nociceptive signals and contains distinct neuronal populations projecting to the amygdala and midbrain (*16–20*). The parabrachial–central amygdala pathway conveys affective pain signals, and MOR-expressing neurons within this pathway provide a candidate substrate for opioid analgesia through inhibition of pain-promoting activity (*21–25*). Whether opioid action within the PBL engages a distinct glutamatergic pathway that promotes dopamine release and reinforcement remains unresolved. Identifying such a pathway would allow comparison of the cellular actions through which the same receptor supports pain relief and reinforcement.

Here, we combined projection-specific receptor deletion, neuronal activity measurements, and circuit manipulations to determine how opioids act on parallel parabrachial pathways. We examined how the direction of opioid-induced changes in neuronal activity relates to analgesia and reinforcement, investigated the receptor interactions underlying noncanonical activation, and tested whether targeting the reinforcement-associated pathway preserves opioid analgesia.

### Distinct PBL circuits for differential opioid actions

To determine whether opioid action within the lateral parabrachial nucleus (PBL) contributes to analgesia and reinforcement, we conditionally deleted *Oprm1*, the gene encoding the μ-opioid receptor (MOR), by locally expressing Cre recombinase in *Oprm1*-floxed mice (Fig. 1A). In control mice, intra-PBL morphine suppressed nocifensive licking during the inflammatory phase of the formalin test. PBL *Oprm1* deletion attenuated this effect without altering responses during the initial acute phase (Fig. 1B and Fig. S1A), supporting a role for local MOR signaling in opioid analgesia. The deletion also reduced morphine-induced hyperlocomotion and fentanyl self-administration while preventing opioid-induced conditioned place preference (Fig. 1, C and D, and Fig. S1B). Thus, MOR signaling within the PBL contributes to both the analgesic and reinforcing effects of opioids.

**Fig. 1.**
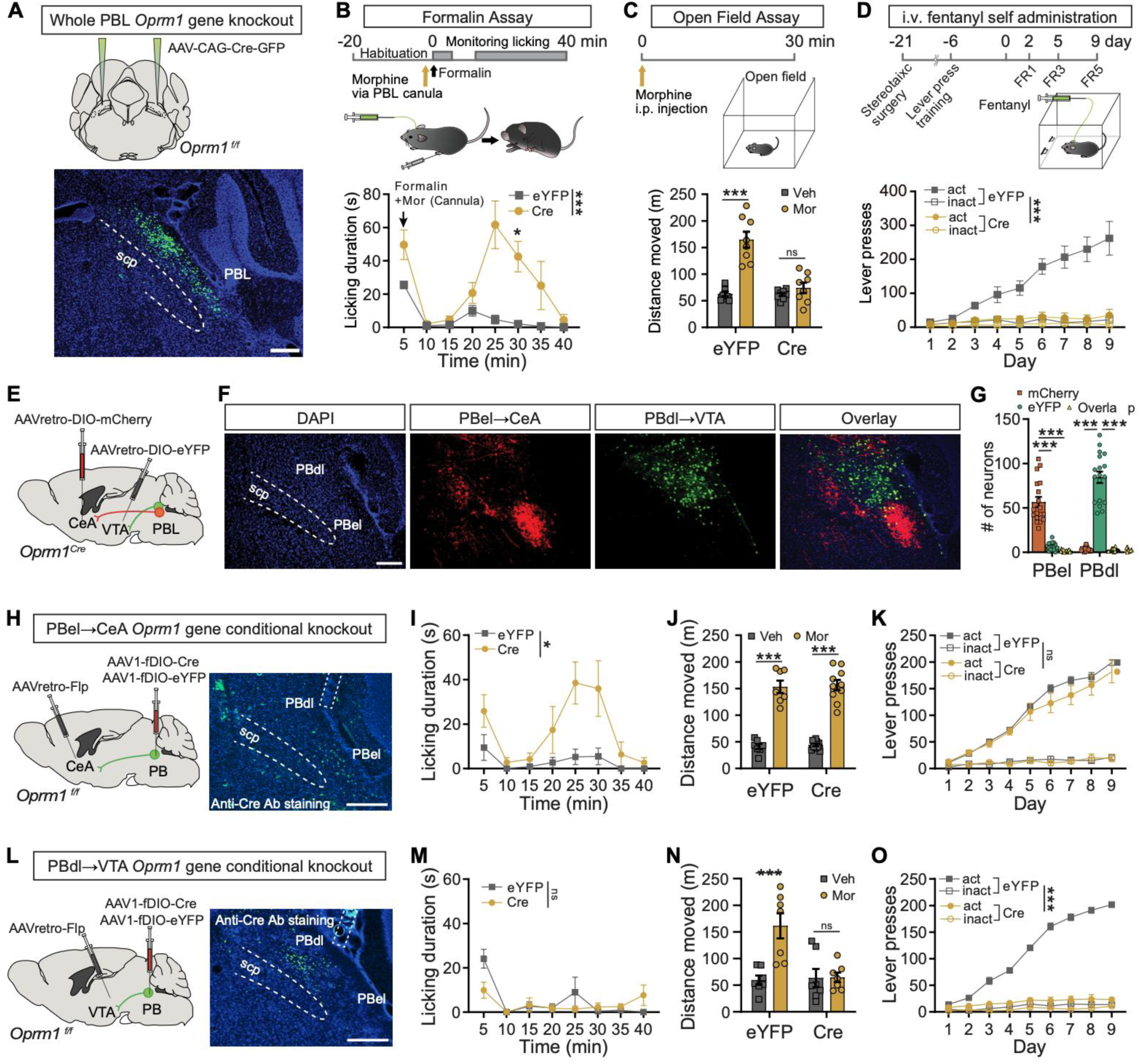
Projection-specific deletion of *Oprm1* dissociates opioid analgesia and reinforcement. (**A**) Strategy for conditional *Oprm1* deletion in the lateral parabrachial nucleus (PBL) and representative Cre expression. (**B–D**) Formalin-evoked licking after intra-PBL morphine administration (B; gray bars on the timeline mark phase I and phase II), locomotion after saline or morphine administration (C), and fentanyl self-administration (D); n = 7 mice per group. (**E–G**) Projection-specific labeling strategy (E), representative images (F), and quantification (G) of *Oprm1*-expressing neurons projecting to the central amygdala (CeA; mCherry) or ventral tegmental area (VTA; eYFP). Each point represents one section; 18 sections from 3 mice. (**H–K**) *Oprm1* deletion in PBel→CeA neurons: strategy and Cre immunostaining (H), formalin assay after intra-PBL morphine administration (I; n = 7 per group), locomotion (J; eYFP, n = 7; Cre, n = 10), and fentanyl self-administration (K; n = 8 per group). (**L–O**) Corresponding experiments targeting PBdl→VTA neurons: strategy and immunostaining (L), formalin assay after intra-PBL morphine administration (M), locomotion (N), and fentanyl self-administration (O); n = 7 mice per group in (M–N) and 8 in (O). Active-lever responses earned intravenous fentanyl under FR1, FR3, and FR5 schedules for 2, 3, and 4 days, respectively; inactive-lever responses did not deliver fentanyl. Scale bars, 500 μm (A, H, L), 100 μm (F). Data are mean ± SEM. Two-way repeated-measures ANOVA with Šídák’s multiple-comparisons test (B–D, G, I–K, M–O); see table S1.

We next asked whether these effects depend on distinct projection-defined populations. Intersectional labeling identified two largely nonoverlapping populations of MOR-expressing neurons: external lateral parabrachial neurons projecting to the central amygdala (PBel→CeA) and dorsolateral parabrachial neurons projecting to the ventral tegmental area (PBdl→VTA) (Fig. 1, E to G). The established role of the parabrachial–amygdala pathway in affective pain provided a basis for testing whether MORs in this population selectively support analgesia (*21, 22*).

Projection-specific deletion of *Oprm1* from PBel→CeA neurons attenuated morphine analgesia while leaving morphine-induced hyperlocomotion and fentanyl self-administration intact (Fig. 1, H to K, and Fig. S1, C and D). Conversely, deleting *Oprm1* from PBdl→VTA neurons preserved morphine analgesia but strongly suppressed hyperlocomotion and fentanyl self-administration (Fig. 1, L to O, and Fig. S1, G and H). Food-reinforced operant responding remained intact after either deletion, arguing against a general impairment in operant performance (Fig. S1, E, F, I, and J). Viral expression and cannula placements were verified histologically (Fig. S1, K and L).

These results establish dissociable requirements for MORs in parallel parabrachial pathways: PBel→CeA MORs support opioid analgesia, whereas PBdl→VTA MORs support opioid reinforcement.

## Morphine exerts opposing effects on parallel parabrachial pathways

Having identified distinct requirements for MORs in analgesia and reinforcement, we asked how morphine affects the activity of the corresponding neuronal populations. We first performed miniscope calcium imaging in freely behaving mice expressing jGCaMP8m in *Oprm1*-expressing PBL neurons (Fig. 2A). Morphine produced heterogeneous responses: approximately 45% of recorded neurons showed decreased calcium activity, whereas 27% showed increased activity (Fig. 2, B to D). Thus, alongside the expected inhibitory response, morphine activated a substantial population of MOR-expressing parabrachial neurons.

**Fig. 2.**
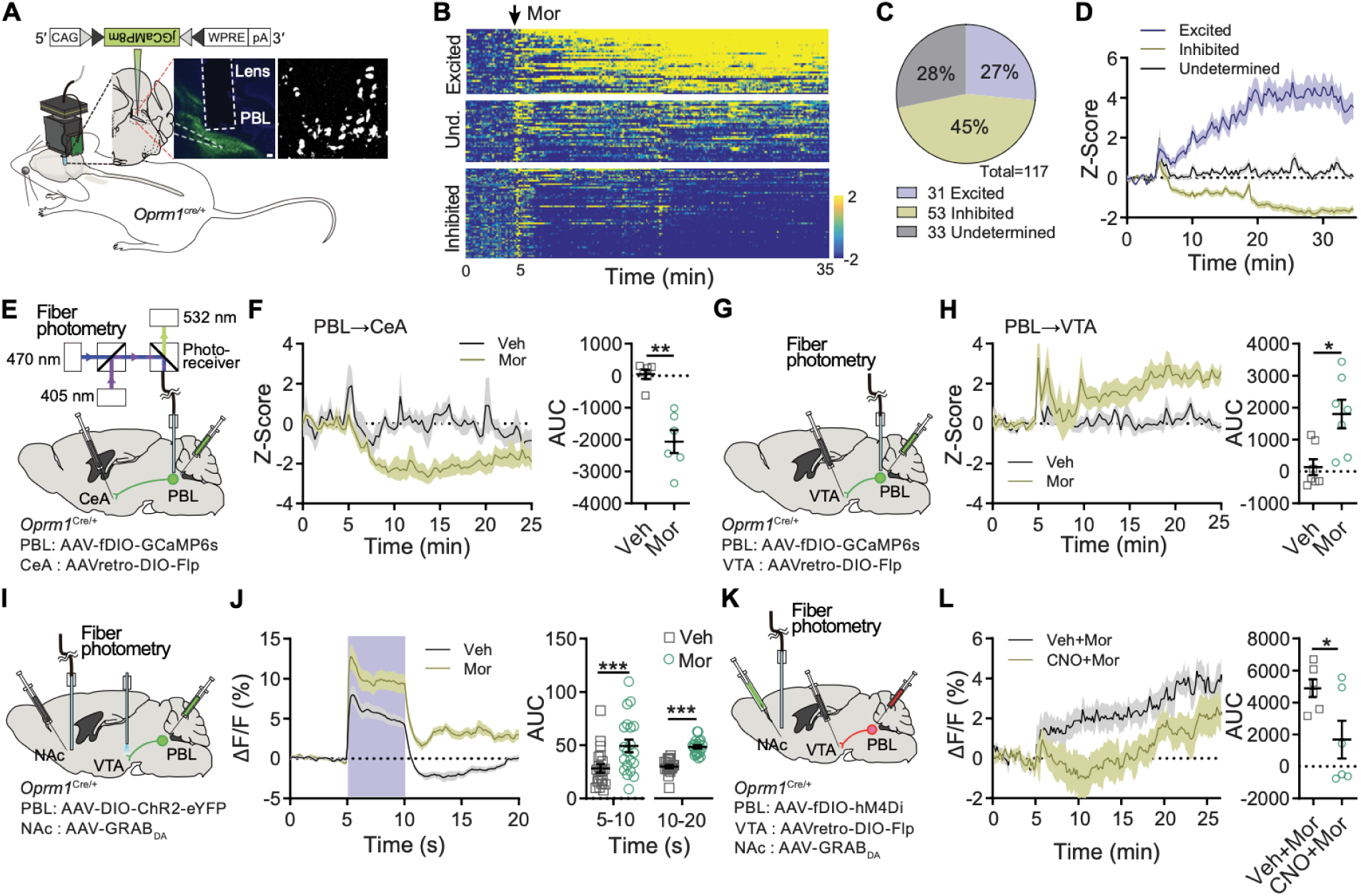
Opposing morphine responses in parabrachial neurons and circuit control of dopamine release. (**A**) Miniscope calcium-imaging strategy and representative jGCaMP8m expression in *Oprm1*-expressing PBL neurons. Scale bar, 100 μm. (**B–D**) Single-neuron responses to morphine (10 mg/kg, i.p.) (B), response-category proportions (C), and mean calcium traces (D); 117 neurons from 3 mice. Baseline activity was recorded for 10 min before injection. Neurons were classified as excited (>3 SD above baseline), inhibited (activity below baseline), or undetermined. (**E–H**) Projection-specific photometry strategies (E, G), calcium traces, and area under the curve (AUC; 5–25 min) following saline or morphine administration in *Oprm1*^PBel→CeA^ neurons (F; n = 6 mice) and *Oprm1*^PBdl→VTA^ neurons (H; n = 7 mice). (**I–J**) Nucleus accumbens GRAB_DA_ recording during photostimulation of *Oprm1*-expressing parabrachial terminals in the VTA (I), and dopamine traces and AUC during (5–10 s) and after (10–20 s) stimulation following saline or morphine administration (10 mg/kg, i.p.) (J). Four mice received five 5 s, 40 Hz stimulation trials at 1-min intervals, yielding 20 trials per condition. (**K–L**) Dopamine-recording strategy during chemogenetic inhibition of *Oprm1*^PBdl→VTA^ neurons (K), and morphine-evoked dopamine traces and AUC following vehicle or CNO administration (5 mg/kg, i.p.), given 20 min before recording, with morphine (10 mg/kg, i.p.) injected 5 min into the recording (L); 6 mice tested under both conditions. Data are mean ± SEM. Two-tailed paired t tests (F, H, L) and two-way repeated-measures ANOVA with Šídák’s multiple-comparisons test (J); see table S1.

To determine whether these opposing responses corresponded to the projection-defined populations identified above, we expressed GCaMP6s intersectionally and recorded calcium activity using fiber photometry. Morphine suppressed activity in *Oprm1*^PBel→CeA^ neurons but increased activity in *Oprm1*^PBdl→VTA^ neurons (Fig. 2, E to H). These responses aligned with the distinct behavioral requirements for MORs in the two pathways, suggesting that opioid analgesia and reinforcement involve inhibition and activation, respectively, of parallel parabrachial populations.

We next examined how the PBdl→VTA pathway engages mesolimbic dopamine neurons. Photostimulation of ChR2-expressing parabrachial terminals evoked short-latency excitatory postsynaptic currents in nucleus accumbens (NAc)-projecting VTA neurons (latency, 2.87 ± 0.16 ms; 30 neurons from three mice). These currents were blocked by the AMPA receptor antagonist CNQX, and terminal stimulation increased postsynaptic firing (Fig. S2, A to C). Parabrachial terminals were distributed throughout the VTA, with greater density in the lateral VTA (Fig. S2, D and E), and *post hoc* tyrosine hydroxylase immunostaining confirmed dopaminergic identity among the recorded neurons (Fig. S2F). These findings establish functional glutamatergic input from MOR-expressing parabrachial neurons to the mesolimbic dopamine system.

Calcium imaging in acute slices containing PBdl→VTA neurons labeled with GCaMP6s from wildtype mice revealed the cellular response to MOR activation. The selective MOR agonist DAMGO increased calcium activity in a subset of these neurons, and these excitatory responses persisted during blockade of action potentials and fast glutamatergic and GABAergic transmission with tetrodotoxin, CNQX, AP5, and bicuculline (Fig. S2, G to J). Their persistence under these conditions supports a cell-autonomous component of MOR-mediated activation.

To test whether activation of this pathway drives dopamine release, we monitored NAc dopamine using the genetically encoded sensor GRAB_DA_. Photostimulation of *Oprm1*^PBdl→VTA^ terminals evoked dopamine transients, which were enhanced following morphine administration (Fig. 2, I and J). Conversely, chemogenetic inhibition of the PBdl→VTA population attenuated morphine-evoked dopamine signals (Fig. 2, K and L). Thus, the opioid-activated parabrachial pathway can drive NAc dopamine release and contributes to the dopamine response to morphine.

## Opposing activity changes in parabrachial pathways mediate analgesia and reinforcement

To determine whether these opposing responses contribute causally to analgesia and reinforcement, we next tested the behavioral consequences of counteracting the neuronal responses produced by morphine. Using projection-specific chemogenetic strategies, we activated *Oprm1*^PBel→CeA^ neurons or inhibited *Oprm1*^PBdl→VTA^ neurons (Fig. 3, A and E).

**Fig. 3.**
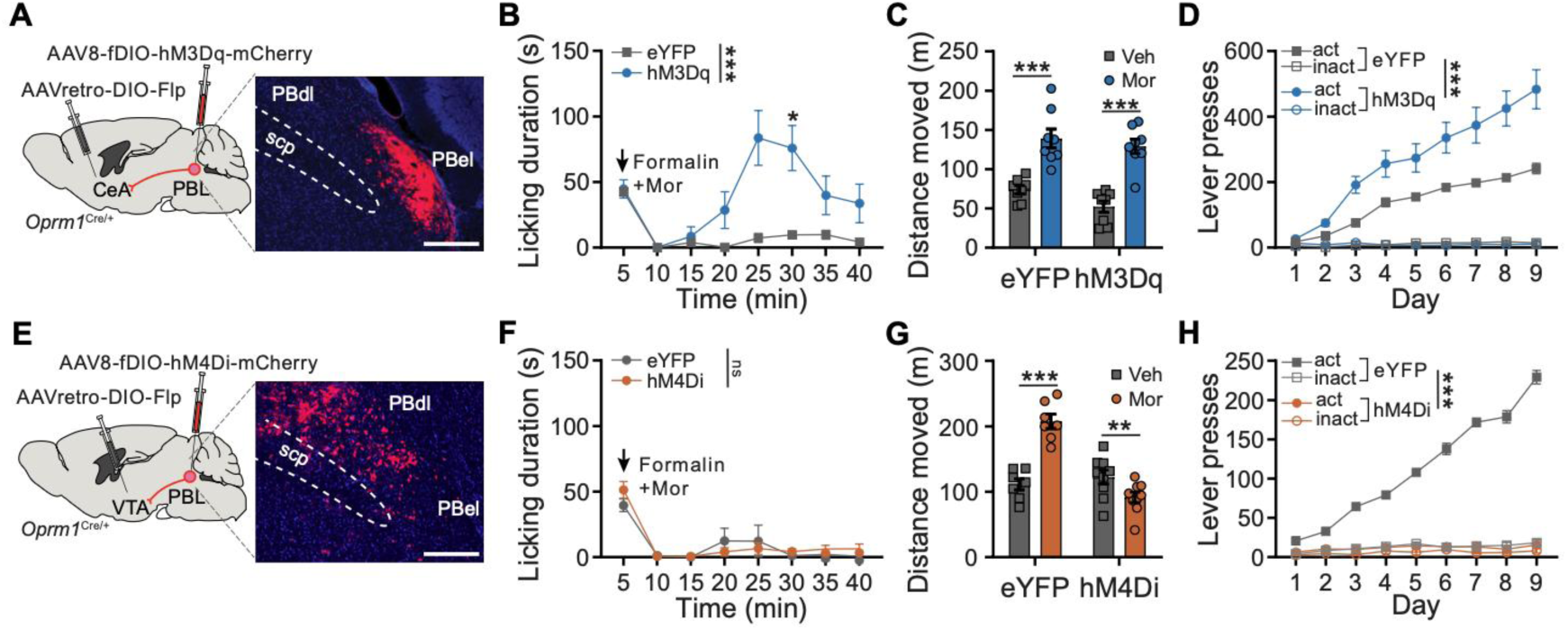
Chemogenetic manipulation of parallel parabrachial pathways to reverse opioid actions differentially affects analgesia and reinforcement. (A–D) Chemogenetic activation of *Oprm1*^PBel→CeA^ neurons: targeting strategy and representative hM3Dq-mCherry expression (A), formalin-evoked licking after morphine administration (B; n = 8 mice per group), locomotion after saline or morphine administration (C; n = 8 per group), and fentanyl self-administration (D; eYFP, n = 7; hM3Dq, n = 8). (E–H) Chemogenetic inhibition of *Oprm1*^PBdl→VTA^ neurons: targeting strategy and representative hM4Di-mCherry expression (E), formalin-evoked licking after morphine administration (F; eYFP, n = 8; hM4Di, n = 9), locomotion after saline or morphine administration (G; eYFP, n = 7; hM4Di, n = 9), and fentanyl self-administration (H; n = 7 per group). Active and inactive lever presses are shown in (D, H). Both control and DREADD-expressing mice received deschloroclozapine (DCZ): 0.1 mg/kg, i.p., 10 min before vehicle or morphine administration in (B–C, F–G), or 0.03 mg/kg, i.v., 10 min before each self-administration session in (D, H). Scale bars, 500 μm (A, E). Data are mean ± SEM. Two-way repeated-measures ANOVA (B–D, F, G) and mixed-effects analysis (H), with Šídák’s multiple-comparisons tests; see table S1.

Chemogenetic activation of *Oprm1*^PBel→CeA^ neurons counteracted morphine analgesia, increasing nocifensive licking during the inflammatory phase of the formalin test (Fig. 3B and Fig. S3A). This manipulation left morphine-induced hyperlocomotion unchanged but increased active lever responding during fentanyl self-administration (Fig. 3, C and D), raising the possibility that fentanyl acted as a negative reinforcer by relieving an aversive state induced by *Oprm1*^PBel→CeA^ activation. Food-reinforced operant responding and the time required to reach the training criterion were unaffected (Fig. S3, B and C). These results support inhibition of the pain-promoting *Oprm1*^PBel→CeA^ pathway as a mechanism of morphine analgesia.

In contrast, chemogenetic inhibition of *Oprm1*^PBdl→VTA^ neurons strongly suppressed morphine-induced hyperlocomotion and fentanyl self-administration while preserving morphine analgesia (Fig. 3, F to H, and Fig. S3D). Food-reinforced responding remained intact, arguing against a general impairment in operant performance (Fig. S3, E and F).

We then tested whether activation of the *Oprm1*^PBdl→VTA^ neurons was sufficient to support reinforcement. Mice expressing ChR2 in *Oprm1*^PBdl→VTA^ neurons acquired operant responding for photostimulation, with increased active lever pressing relative to control mice (Fig. S3, G and H). Elevated responding persisted during a probe conducted without photostimulation 10 days after the final training session (Fig. S3I). Together, these experiments link the opposing neuronal responses to distinct behavioral outcomes: counteracting inhibition of *Oprm1*^PBel→CeA^ neurons weakens analgesia, whereas suppressing the opioid-activated *Oprm1*^PBdl→VTA^ neurons reduces reinforcement while preserving analgesia.

## DOR dependence of MOR-evoked activation

The opposing morphine responses of MOR-expressing parabrachial populations raised the question of whether differences in opioid receptor composition contribute to this divergence. We profiled PBL gene expression using multiplexed error-robust fluorescence *in situ* hybridization (MERFISH; Fig. 4A and Fig. S4). Transcriptional clustering identified distinct neuronal populations within the PBel and PBdl subdivisions (Fig. 4, B to E). Previous anatomical studies have documented both co-expression and segregation of MOR and δ-opioid receptors (DORs) across CNS circuits (*26–28*). We therefore asked whether the relative abundance of their transcripts differed between PBdl and PBel neurons. The *Oprd1*/*Oprm1* expression ratio was higher in PBdl neurons than in PBel neurons (Fig. 4, F to I), raising the possibility that differences in relative DOR expression may contribute to the opposing responses to morphine.

**Fig. 4.**
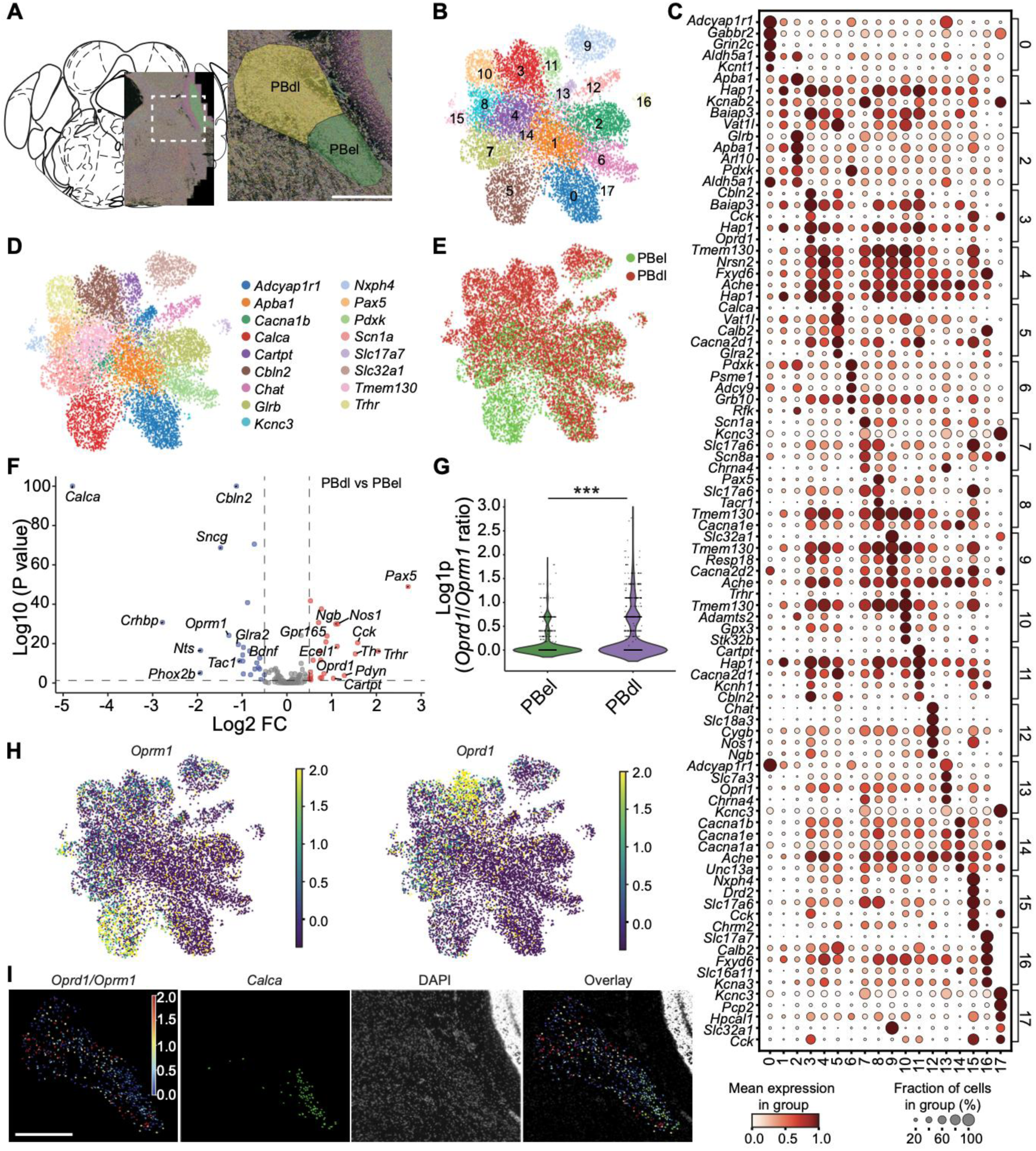
Spatial transcriptomic profiling of PBel and PBdl neurons. (**A**) Representative MERFISH image identifying the external lateral (PBel) and dorsal lateral (PBdl) subdivisions of the PBL (Total 10,164 cells from 7 mice). (**B**) UMAP embedding of PBL neurons colored by Leiden cluster. (**C**) Expression of selected differentially expressed genes across clusters. Dot size indicates the fraction of cells expressing each gene; color indicates mean expression. (**D**) Clusters annotated by marker-gene expression. (**E**) Distribution of PBel-derived (green) and PBdl-derived (red) neurons. (**F**) Differential gene expression between PBdl and PBel neurons. Red and blue indicate genes enriched in PBdl and PBel, respectively. (**G**) Distribution of the *Oprd1/Oprm1* expression ratio in *Oprm1*-expressing PBel (green) and PBdl (purple) neurons. The ratio was computed per cell from linear normalized counts and log1p-transformed; the y axis shows log1p(*Oprd1/Oprm1*). Analysis was restricted to neurons with detectable *Oprm1*, so the denominator was non-zero for every cell analyzed: n = 780 of 2,856 PBel (27.3%) and 1,089 of 7,308 PBdl (14.9%) neurons passing quality control, from 7 mice. (**H**) UMAP feature plots of volume-normalized, median-count-normalized, log-transformed *Oprm1* and *Oprd1* expression; color scale, 0–2.0. (**I**) Spatial maps of the *Oprd1/Oprm1* ratio, *Calca* expression, DAPI staining, and overlay. Scale bars, 500 μm (A, I). Wilcoxon rank-sum test (F) and Two-tailed Mann–Whitney U test (G); see table S1.

Previous studies have shown that MOR:DOR interactions alter receptor signaling and that co-expression of DOR can shift responses to MOR agonists from inhibition to activation in cellular systems (*29–31*). We therefore examined MOR:DOR-associated immunoreactivity in PBdl→VTA neurons using a previously characterized heteromer-selective antibody (*32*). Labeling was detected in these neurons and was markedly reduced following projection-specific deletion of *Oprd1* (Fig. 5, A to C), consistent with MOR:DOR complexes in this population.

**Fig. 5.**
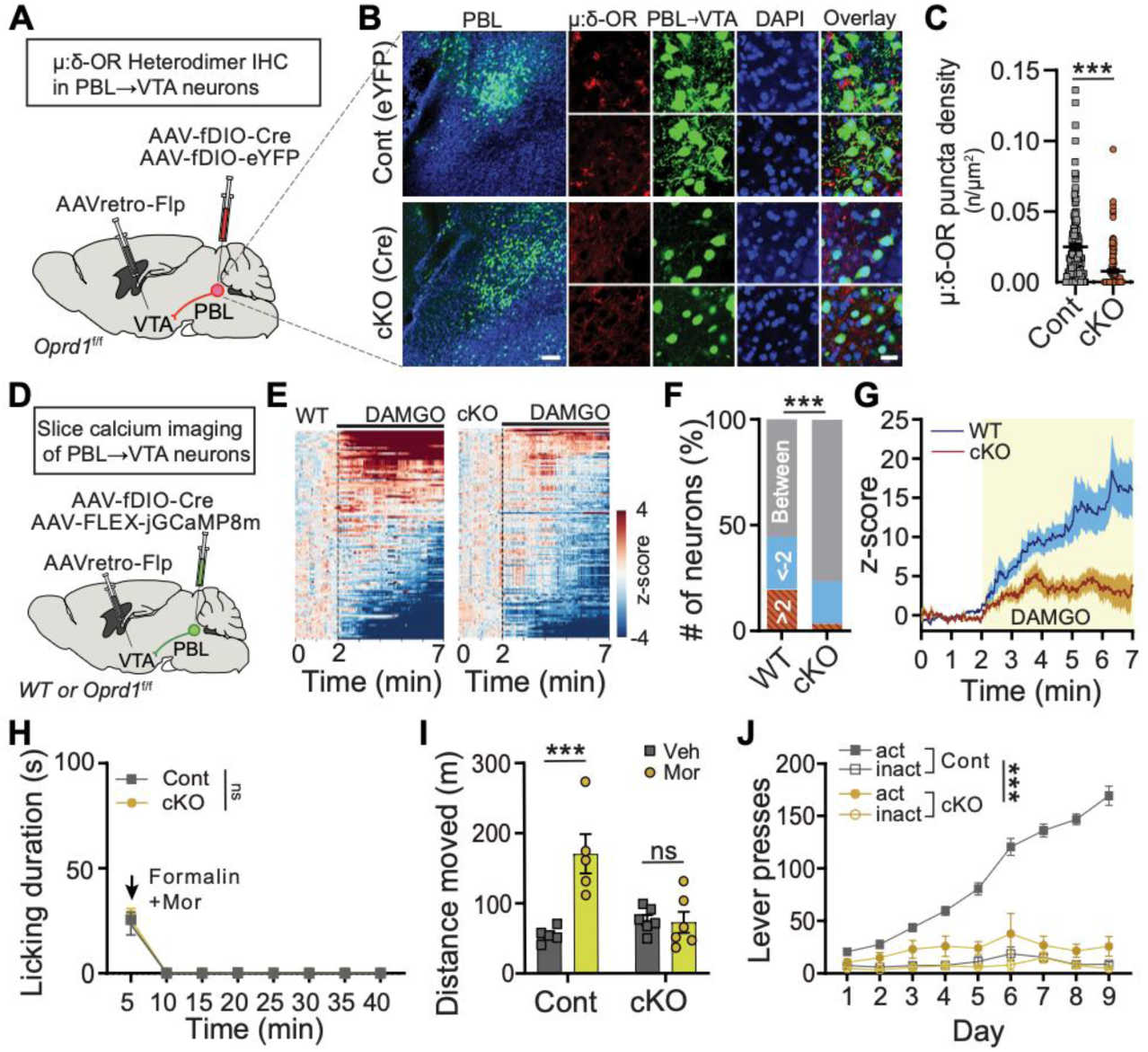
DOR dependence of MOR-evoked activation in VTA-projecting parabrachial neurons. (**A**) Intersectional strategy for conditional *Oprd1* deletion in PBdl→VTA neurons of *Oprd1*-floxed mice. (**B**) Representative immunoreactivity detected with a MOR:DOR heteromer-directed antibody in eYFP-labeled PBdl→VTA neurons from control and conditional knockout (cKO) mice. Scale bars, 100 μm (left), 20 μm (right). (**C**) Immunoreactive puncta density; 141 cells from 3 control mice and 160 cells from 3 cKO mice. (**D**) Projection-targeted slice calcium-imaging strategy for intersectional jGCaMP8m expression (retrograde Flp, Flp-dependent Cre, Cre-dependent jGCaMP8m) in wildtype and *Oprd1-*floxed mice (WT and cKO, respectively). (**E**) Single-neuron responses to DAMGO (1 μM); WT, 112 neurons from 3 mice; cKO, 120 neurons from 4 mice. (**F**) Proportions of neurons showing increased (z score > 2), decreased (z score < −2), or unchanged calcium activity during DAMGO application. (**G**) Mean calcium traces of neurons showing increased activity; WT, n = 22 neurons; cKO, n = 4 neurons. (**H–J**) Behavioral effects of *Oprd1* deletion in PBdl→VTA neurons: formalin-evoked licking after morphine administration (H; Cont, n = 5; cKO, n = 6), locomotion after saline or morphine administration (I; Cont, n = 5; cKO, n = 6), and fentanyl self-administration (J; Cont = 7; cKO = 7). Data are mean ± SEM. Two-tailed Mann–Whitney U test (C), chi-square contingency test (F), and two-way repeated-measures ANOVA with Šídák’s multiple-comparisons test (H–J); see table S1.

We next tested whether DOR contributes to the DAMGO-evoked activation. Conditional deletion of *Oprd1* from PBdl→VTA neurons markedly reduced the proportion of neurons showing DAMGO-induced calcium increases (Fig. 5, D to G, and Fig. S5, A and B). Thus, DOR is required for the full excitatory response to selective MOR activation.

We then assessed the behavioral effects of conditional *Oprd1* deletion in PBdl→VTA neurons. DOR deletion suppressed morphine-induced hyperlocomotion and fentanyl self-administration while sparing morphine analgesia (Fig. 5, H to J, and Fig. S5C). Formalin responses in the absence of morphine and food-reinforced operant performance were unchanged (Fig. S5, D to F). In a complementary experiment, crossing *Oprm1*-Cre mice with *Oprd1*-floxed mice deleted DOR from MOR-expressing populations (Fig. S5G). These mice showed reduced morphine-induced hyperlocomotion and fentanyl self-administration while retaining morphine analgesia (Fig. S5, H to J). Together, the cellular and behavioral findings support a functional contribution of MOR:DOR interactions in the PBdl→VTA pathway to opioid-induced MOR-activation and reinforcement.

## Pharmacological dissociation of reinforcement and seeking from analgesia

To test whether the receptor interaction implicated by these experiments could be targeted pharmacologically, we used D24M, a bivalent antagonist reported to preferentially inhibit MOR:DOR heteromer signaling (*33, 34*). In acute slices, D24M pretreatment reduced the proportion of PBdl→VTA neurons exhibiting DAMGO-induced calcium increases (Fig. S6, F to H), providing pharmacological evidence consistent with the effect of *Oprd1* deletion.

We next infused D24M locally into the PBL through bilateral cannulas (Fig. 6A and Fig. S6A). Administration during acquisition reduced active lever responding for fentanyl. In a separate group that acquired self-administration before treatment, D24M administered during extinction suppressed responding when fentanyl was no longer available (Fig. 6B). Both treatment groups showed reduced active lever responding in a probe test conducted two weeks after the final extinction session (Fig. 6C). Food-reinforced operant performance was preserved, and inactive lever responding during the probe did not differ between groups (Fig. S6, B to E).

**Fig. 6.**
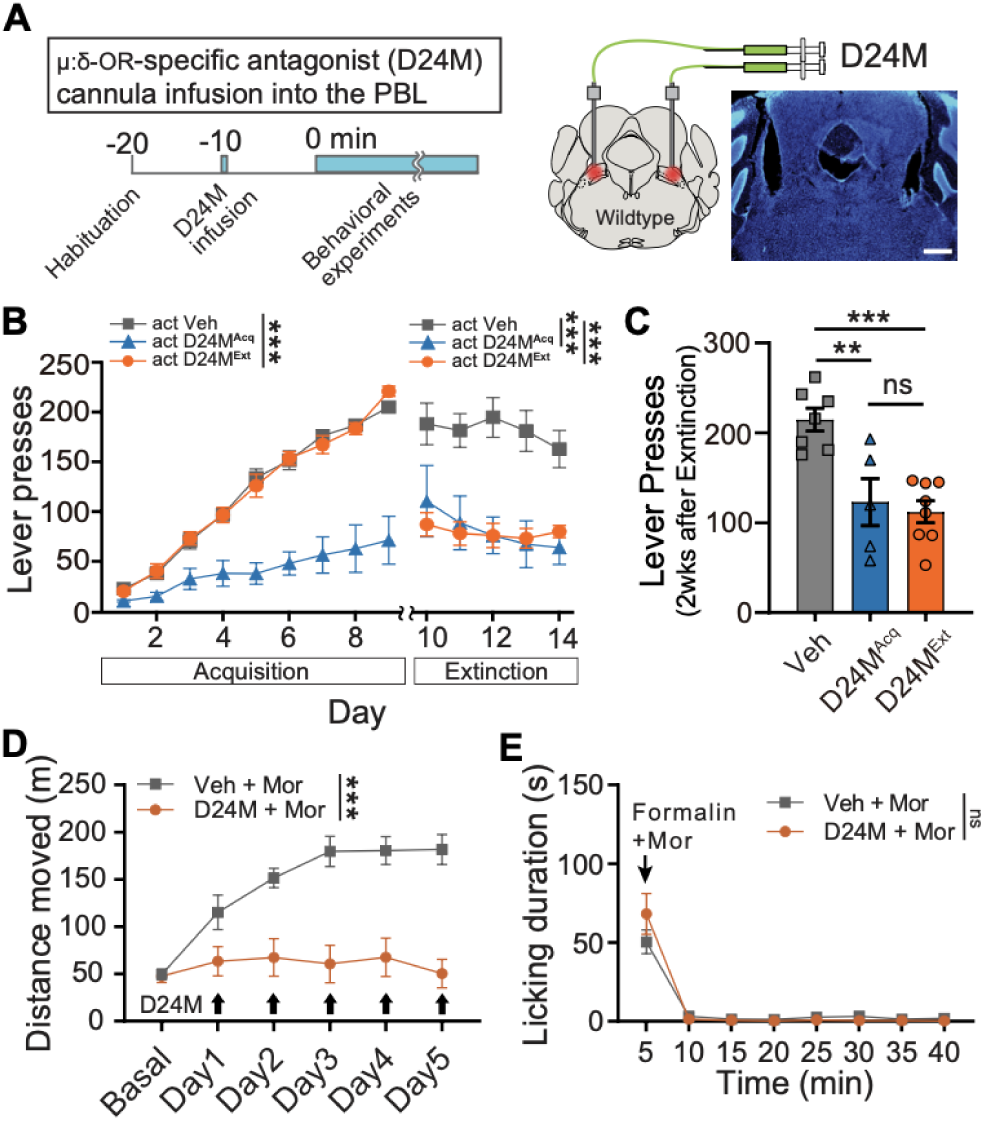
Local pharmacological targeting of MOR:DOR signaling suppresses opioid reinforcement and seeking. (**A**) Intra-PBL D24M infusion strategy and representative cannula placement. D24M (1 nmol in 1 μl per side over 30 s) was infused bilaterally 10 min before designated behavioral sessions. Scale bar, 500 μm. (**B**) Active lever presses during 9 days of fentanyl self-administration followed by 5 days of extinction. Vehicle controls received artificial cerebrospinal fluid before each session. D24M^Acq^ and D24M^Ext^ groups received D24M before acquisition and extinction sessions, respectively. Vehicle, n = 7; D24M^Acq^, n = 5; D24M^Ext^, n = 8 mice. (**C**) Active lever presses during a fentanyl-free seeking probe 2 weeks after the final extinction session. (**D**) Locomotor responses across repeated morphine-treatment days following intra-PBL vehicle or D24M administration. (**E**) Formalin-evoked licking following morphine administration and intra-PBL vehicle or D24M infusion. n = 8 mice per group in (D–E). Data are mean ± SEM. Two-way repeated-measures ANOVA with Šídák’s multiple-comparisons test (B, D, E) and one-way ANOVA with Tukey’s multiple-comparisons test (C); see table S1.

Intra-PBL D24M also attenuated morphine-induced hyperlocomotion (Fig. 6D). In contrast, morphine retained its ability to suppress formalin-evoked nocifensive behavior following D24M treatment (Fig. 6E). These findings show that local pharmacological targeting of MOR:DOR-associated signaling reduces opioid reinforcement and seeking while preserving analgesia in the tested assay.

## Discussion

Our findings identify opposing opioid actions in parallel glutamatergic parabrachial pathways that support analgesia and reinforcement. Projection-specific deletion of *Oprm1* established dissociable requirements for MORs in PBel→CeA and PBdl→VTA neurons, whereas neuronal recordings and circuit manipulations linked these behavioral effects to inhibition and activation, respectively. The *Oprm1*^PBel→CeA^ findings provide causal confirmation that opioid inhibition of a pain-promoting pathway contributes to analgesia. In contrast to this canonical response, the activation of *Oprm1*^PBdl→VTA^ neurons reveals a distinct cellular action through which opioids recruit mesolimbic dopamine signaling and reinforcement. Together, these results connect the direction of opioid action within defined neuronal populations to separable behavioral outcomes.

The *Oprm1*^PBdl→VTA^ findings address an unresolved component of opioid reinforcement circuitry. Classical disinhibition models explain dopamine neuron activation through opioid suppression of GABAergic inputs (*9, 10*). However, blocking glutamatergic transmission in the VTA prevents morphine-induced dopamine neuron excitation, demonstrating a requirement for excitatory input without identifying its source or establishing how opioids act on the neurons supplying it (*10*). Genetic evidence further implicates MOR-expressing glutamatergic neurons: deleting *Oprm1* from *Vglut2*-expressing neurons abolishes morphine-induced hyperlocomotion, whereas deletion from *Vgat*-expressing neurons produces a smaller reduction (*14*). Our study identifies a projection-defined glutamatergic population in which MORs are necessary for fentanyl self-administration and whose activity increases following morphine administration. Activation of this pathway drives reinforcement and dopamine release, while its inhibition reduces fentanyl self-administration and morphine-evoked dopamine release. These findings establish an excitatory circuit mechanism for opioid reinforcement. In rat VTA slices, the selective MOR agonist, DAMGO also directly excited a subset of dopamine neurons(*35*). How these excitatory mechanisms converge with MOR-sensitive inhibitory pathways, and how their contributions vary with opioid exposure and behavioral state, remain to be determined.

The functional diversity of the parabrachial nucleus provides an important context for this mechanism. Previous studies established the parabrachial-amygdaloid pathway as a substrate for affective pain and implicated MOR-expressing neurons within this pathway in opioid modulation of pain-related behavior (*17, 21, 22*). Our projection-specific receptor deletion and chemogenetic experiments strengthen this framework by demonstrating that MOR signaling and suppression of *Oprm1*^PBel→CeA^ activity contribute to morphine analgesia. Parabrachial-to-VTA projections have been implicated in both aversive processing and reinforcement, with behavioral effects varying across experimental conditions and stimulation patterns (*36–41*). Related work links parabrachial circuits to gut-induced reward and motivated gnawing and shows that VTA-projecting parabrachial neurons respond to taste stimuli (*42–44*). These findings argue against assigning parabrachial outputs a uniformly aversive function and emphasize the need to resolve their constituent neuronal populations. Our results identify a MOR-expressing component that responds to opioids with activation and drives dopamine release and reinforcement. Whether these neurons overlap with populations engaged by natural rewards or aversive stimuli remains unresolved. Likewise, increased pressing for fentanyl during activation of *Oprm1*^PBel→CeA^ neurons could reflect negative reinforcement if fentanyl relieved an aversive state induced by pathway activation. This possibility remains to be tested.

The receptor mechanisms underlying *Oprm1*^PBdl→VTA^ activation extend established evidence that MOR responses depend on their molecular context. Co-expression of MOR and DOR can alter receptor pharmacology and convert MOR agonist responses from inhibition to activation in cellular systems (*29–31*). MOR:DOR heterodimerization has also been reported to alter β-arrestin2 recruitment and the spatiotemporal organization of ERK signaling (*45*). In our experiments, excitatory calcium responses to the selective MOR agonist DAMGO persisted during blockade of action potentials and fast synaptic transmission, supporting a cell-autonomous component. Deleting *Oprd1* in this pathway markedly reduced these responses, indicating that DOR contributes to the excitatory action initiated by MOR activation. Together with MOR:DOR-associated immunoreactivity and sensitivity to D24M, these findings support functional interaction between the receptors. They do not yet resolve whether a particular physical heteromer configuration is necessary for activtation or identify the downstream signaling and ion-channel mechanisms. Heteromer-associated ERK signaling provides a molecular precedent for altered receptor function but does not itself explain the calcium response observed here. Reports that chronic morphine increases MOR:DOR heteromer abundance, together with recent evidence for dynamic and pharmacologically targetable heterodimers, raise the further question of whether repeated opioid exposure modifies this excitatory mechanism in parabrachial neurons (*32, 46, 47*).

The behavioral effects of local D24M administration provide a pharmacological demonstration that opioid reinforcement and seeking can be reduced while preserving analgesia. D24M suppressed fentanyl self-administration and responding during extinction, with reduced responding also observed at a subsequent probe, while leaving morphine analgesia intact in the formalin assay. These effects are consistent with the cellular and genetic evidence implicating MOR:DOR interaction, although local drug delivery does not isolate a single projection or establish efficacy after systemic administration. Whether this approach preserves analgesia across pain conditions and opioid exposure histories will require further investigation. The broader implication is that opioid effects can be separated by targeting the receptor interactions and cellular responses operating within particular circuits. Defining the mechanisms that enable opioid activation may therefore provide a route to limiting reinforcement while retaining the inhibitory actions that support pain relief.

## Supplementary Information

### Materials and Methods

#### Animals

All animal experiments were approved by the Institutional Animal Care and Use Committee (IACUC) of the Salk Institute for Biological Studies in accordance with National Institutes of Health (NIH) guidelines for the care and use of laboratory animals. Male and female C57BL/6 (wildtype, JAX stock: 000664) and *Oprm1*-Cre:GFP (JAX stock: 035574), *Oprm1*-f/f (JAX stock: 030074), and *Oprd1*-f/f (JAX stock: 030075) mice aged 6–16 weeks were used for all experiments. All genetically modified mouse lines were verified via PCR before experimental procedures. Mice were housed on a 12-h light/dark cycle and provided with food and water *ad libitum*, unless otherwise stated.

#### Histology

Mice were euthanized with CO₂ at a flow rate of 3 L/min (LPM) and transcardially perfused with cold 4% paraformaldehyde (PFA, 19210, Electron Microscopy Sciences, USA) in phosphate buffer (PB). Brains were postfixed in 4% PFA overnight at 4 °C and subsequently cryoprotected in 30% sucrose in phosphate-buffered saline (PBS) for at least 18 h before cryosectioning. Brains were cut into 50 µm thick coronal slices using a CM-1950 cryostat (Leica, Germany) and stored in PBS before mounting. The slices were mounted on Superfrost microscope slides (Fisher Scientific, USA) with DAPI containing Fluoromount-G mounting media (Southern Biotech, USA) to reduce fluorescence fading and DAPI staining.

#### Stereotaxic viral injection and fiber/cannula implantation

All surgeries were performed in accordance with Salk guidelines for aseptic surgical procedures. Mice were anesthetized with isoflurane (5% induction, 1.0 -1.5% maintenance with a nose cone; Dräger Vapor 2000, Draeger, Inc., USA) and placed into a stereotaxic instrument (David Kopf Instruments, USA). A heating pad was used to maintain body temperature at 37 °C. A small craniotomy (0.5 mm diameter) was made over the injection or implantation site (Foredom, USA). Viral injections were performed using a Nanoject (Nanoject II, Drummond Scientific, USA) with a pulled borosilicate glass capillary (tip opening ∼20 μm in diameter). The virus was delivered at 5 nL/s in repeated pulses with a 5-s interval, with the number of cycles set according to the target volume. After injection, the capillary was left in place for approximately 10 min and then slowly retracted. For optogenetic manipulation (200 μm core, 0.22 numerical aperture (NA); Polymicro FVP200220240) and fiber photometry (400 μm core, 0.5 NA; Thorlabs FP400URT) experiments, optic fibers were implanted. For local drug microinfusion, bilateral cannulas (35 G, 3 mm center-to-center spacing; Protech International, USA) were implanted. Implantations were conducted at the coordinates listed below. Two anchoring screws were placed over the motor cortex to secure the implants, and dental cement was applied to the skull (Lang Dental Manufacturing, USA).

All viruses were obtained from the Salk Institute Viral Vector core (GT3-core) or Addgene: AAVDJ-CAG-Cre-GFP (1.46E+13, genomic copies per milliliter; GC/mL), AAVDJ-CAG-GFP (1.42E+12 GC/mL), AAVrg-hSyn-DIO-mCherry (2.2E+13 GC/mL, Addgene_50459), AAVrg-Ef1a-DIO-eYFP (2.4E+13, Addgene_120252), AAVrg-EF1a-FLPo-WPRE-hGHpA (4.0E+12 GC/mL, Addgene_1710445), AAV9-EF1a-fDIO-Cre (1.3E+13 GC/mL, Addgene_121675), AAV8-EF1a-fDIO-EYFP (2.1E+12 GC/mL), AAV1-CAG-FLEX-jGCaMP8m-WPRE (2.2E+13 GC/mL, Addgene_162381), AAV8-EF1a-fDIO-GCaMP6s (9.0E+12 GC/mL, Addgene_105714), AAVDJ-EF1a-DIO-hChR2(H134R)-EYFP-WPRE-pA (2.4E+12 GC/mL), AAV8-EF1a-fDIO-hChR2(H134R)-EYFP (1.23E+12 GC/ml), AAV1-hSyn-mGRAB_DA_2h (2.8E+12 GC/mL), AAVrg-EF1a-DIO-FLPo-WPRE-hGHpA (5.0E+12 GC/mL, Addgene_171045), AAV8-hSyn-fDIO-hM4Di-mCherry-WPREpA (2.1E+13 GC/mL, Addgene_154867), AAV8-hSyn-fDIO-hM3Dq-mCherry-WPREpA (2.8E+13 GC/mL, Addgene_154868), AAV2-EF1a-DIO-EYFP (2.12E+12 GC/mL). All viruses were injected into the PBL (ML ±1.35 mm from midline, AP -5.2 mm from bregma, and DV -3.25 mm from skull) bilaterally at a volume of 300 nL per site, except for AAV-DIO-jGCaMP8m and AAV-fDIO-GCaMP6s, for which 500 nL and 400 nL, respectively, were injected at the imaging site. The viral injection volume into the CeA (ML: ± 2.9 mm, AP: -1.2 mm, and DV: -4.6 mm) and VTA (ML: ± 0.4 mm, AP: -3.3 mm, and DV: -4.3 mm) for retrograde tracing was 500 nL. For CTB tracing, CTB-555 and CTB-647 (C34775 and C34778, Invitrogen, USA) (200 nL 0.5% in saline) were injected into lNAc (ML: ± 1.6 mm, AP: 0.98 mm, and DV: -4.6 mm) and mNAc (ML: ±0.45 mm, AP: 1.5 mm, and DV: -4.35 mm) 7 days before the experiments. The implantation coordinates were as follows: lateral PBL (ML ±1.50 mm, AP -5.2 mm, and DV -3.3 mm, or ML ±2.05 mm, AP -5.2 mm, and DV -3.35 mm with a 10° angle); VTA (ML ±1.30 mm, AP -3.3 mm, and DV -4.0 mm with a 10° angle); PBdl for PBL→VTA fiber photometry (ML ±1.35 mm, AP -5.2 mm, and DV: -3.10 mm; for oICSS: ML ± 1.89 mm, AP -5.2 mm, and DV -3.16 mm with a 10° angle); PBel for PBL→CeA fiber photometry (ML ±1.50 mm, AP -5.2 mm, and DV -3.45 mm); and lNAc for dopamine monitoring (ML -1.6 mm, AP +0.98 mm, and DV -4.4 mm).

#### Single-cell calcium imaging of PBL neuronal responses to morphine

After GRIN lens implantation, mice were single housed. Calcium activity was recorded at 10 Hz and 0.4–1 mW/mm^2^ LED power using an Inscopix nVista miniature microscope. Recordings began 4–8 weeks after implantation, once clear single-cell signals were observed in freely moving mice in their home cages. Mice were attached to the miniscope and allowed to habituate in the home cage three times before the actual recording. Behavior was recorded by a Gigabit Ethernet (GigE) camera (DFK 33GX236, The Imaging Source) which was synchronized with miniscope via TTL signal. Mice were allowed to explore in the apparatus (30 cm × 30 cm × 25 cm) for 10 min to record baseline neuronal activity. Mice were then injected with morphine (10 mg/kg; morphine sulfate pentahydrate; M1167, Spectrum Chemical; all doses are expressed as the salt) to assess neuronal responses. Inscopix data processing software was used for data post-processing with 2x spatial downsampling, fixing the defective pixels, spatial band-pass filtering, and motion correction using the first frame as the global reference frame. Single cells were identified by the CNMFe algorithm and then validated manually. The output unit was dF over noise and z-scored throughout the whole trace.

#### GCaMP fiber photometry

Fiber photometry recordings were acquired using a pyPhotometry system. The 405 nm and 460 nm channels were recorded at 100 Hz as the reference and calcium signal. For experiments measuring projection-specific responses to morphine, after connecting the patch cord, mice were allowed to explore a custom apparatus (30 cm × 30 cm × 25 cm) for 10 min, then saline or morphine (10 mg/kg, i.p.) was administered. Calcium activity was then recorded for 30 min. Data were processed using custom Python script for filtering, motion correction, and fitting. Baseline z score was used by calculating (Calcium signal -mean of baseline Calcium Signal) / standard variation of baseline Calcium Signal. The area under the curve (AUC) was calculated by Pandas trapz function.

#### Dopamine fiber photometry

The GRAB_DA_ dopamine sensor was a gift from Xin Jin’s laboratory. In all dopamine-monitoring experiments, AAV-hSyn-GRAB_DA_ was injected into the lateral nucleus accumbens (lNAc) and an optical fiber was implanted over the same site. Dopamine signals were recorded with a pyPhotometry fiber photometry system; the 405 and 460 nm channels, sampled at 100 Hz, served as the isosbestic reference and dopamine signal, respectively. Behavioral video was captured with a GigE camera synchronized to pyPhotometry. Data were preprocessed and analyzed using the same procedure as for calcium fiber photometry.

For combined optogenetic stimulation and dopamine monitoring, AAV-DIO-ChR2 was injected into the PBL and an optical fiber was implanted over the VTA of *Oprm1^Cre/+^* mice. Patch cords were connected 10 min after intraperitoneal (i.p.) administration of saline or morphine. Mice explored the testing apparatus for 5 min, after which light stimulation (470 nm, 5 mW/mm², 40 Hz, 4 ms pulse width, 5 s) was delivered five times at 1 min intervals.

For combined chemogenetic inhibition and dopamine monitoring, *Oprm1*^PBdl→VTA^ neurons were targeted by injecting AAV-fDIO-hM4Di into the PBL and AAVretro-DIO-Flp into the VTA of *Oprm1^Cre/+^* mice. On alternating days, mice received saline or CNO (5 mg/kg, i.p.; Item No. 16882, Cayman, USA).

Twenty minutes after injection, patch cords were attached and mice explored the testing apparatus for a 5 min baseline, after which morphine was administered (i.p.) and dopamine was recorded for a further 25 min.

#### Behavioral assays

Mouse behavior was recorded with a GigE camera and automatically tracked and analyzed using tracking software (EthoVision XT 12, Noldus Information Technology) under identical conditions for control and experimental groups.

#### Open-field test

Mice were acclimated for 2 days with saline injections, and on the last day of acclimation, baseline locomotor activity was recorded for 30 min in the testing apparatus (30 cm × 30 cm × 30 cm). The following day, mice were administered morphine (20 mg/kg, i.p.) and locomotor activity was recorded for 30 min. For chemogenetic experiments, deschloroclozapine dihydrochloride (DCZ; cat. no. HB9126, Hello Bio, UK; 0.1 mg/kg, i.p.) or saline (vehicle) was administered 10 min prior to morphine injection. For the optogenetic locomotor speed test, blue light (470 nm, 40 Hz, 5 ms pulse width) was delivered during a 5-s stimulation period flanked by 10-s pre- and post-stimulation periods (pre–light–post, 10–5–10 s). This stimulation sequence was repeated five times per mouse, and locomotor speed was tracked and averaged across the five repetitions for each period. Speed during the stimulation and post-stimulation periods was compared with the pre-stimulation period within each group.

#### Optogenetic intracranial self-stimulation (oICSS) test

oICSS experiments were conducted in sound-attenuated operant conditioning chambers (21.6 cm × 17.8 cm × 12.7 cm; Med Associates Inc., USA) equipped with two retractable levers and a centered house light on the opposite wall. A bilateral patch cable was attached to the mouse’s head, and light stimulation was delivered at a frequency of 10 Hz using a Master-8 stimulator (AMPI). Each active lever press triggered 3 s of light stimulation, followed by a 5-s timeout period during which both levers were retracted and the house light was extinguished. Inactive lever presses had no programmed consequences. Active and inactive lever presses were recorded throughout each session.

#### Conditioned place preference test

At least 2 weeks after viral injection, mice were allowed to freely explore a custom-made conditioned place preference (CPP) apparatus consisting of two chambers (each 30 cm × 30 cm × 30 cm) connected by a corridor (5 cm × 9 cm × 30 cm) for 15 min to assess baseline place preference (pretest). The day after the pretest, conditioning was performed for five consecutive days. Each day, mice underwent two conditioning sessions separated by at least 4 h. In one session, mice received saline (i.p.) and were confined to their initially preferred chamber for 30 min, whereas in the other session, they received morphine (20 mg/kg, i.p.) and were confined to their initially non-preferred chamber for 30 min. The order of saline and morphine sessions was randomized across days and animals. Between sessions, mice were returned to their home cages. One day after the last conditioning session, mice were allowed to move freely in the apparatus for 15 min (posttest), and the time spent in the morphine-paired chamber before and after conditioning was analyzed using EthoVision.

#### Formalin assay

To measure the analgesic effect of morphine, we measured licking behavior induced by subcutaneous formalin injection into the left hind paw of awake mice. Mice were habituated to the chambers for 30 min on the day before testing. On the test day, mice received morphine either systemically (i.p., 10 mg/kg) or by local intra-PBL microinfusion via bilateral cannulas (2.3 µg [3 nmol] in 1 µl over 30 s). Subsequently, 2% formalin (10 µl) was injected into the left hind paw, and the mice were immediately placed in a Plexiglas chamber (10 × 10 × 13 cm) on a transparent glass platform. A USB camera was positioned beneath the platform to record mouse behavior for 40 min. The duration of licking and rapid flicking of the formalin-injected hind paw were quantified, and cumulative licking time was calculated in 5-min bins. Responses during the acute phase (phase I; 0–5 min after injection) and the inflammatory phase (phase II; 10–40 min after injection) were further calculated.

For assays involving DREADD-induced circuit-specific modulation, DCZ (0.1 mg/kg, i.p.) was administered 10 min before vehicle or morphine administration and formalin injection. For D24M experiments, D24M (provided by the Streicher laboratory; 1 nmol in 1 µl over 30 s) was administered via bilateral intracranial cannulas 10 min before the session.

#### Gene selection for MERFISH measurements

To map the molecular landscape of the parabrachial nucleus (PBN), a 140-gene MERFISH panel was curated through a combination of literature-derived cell-type markers and differential expression analysis using the Allen Brain Atlas In Situ Hybridization (ISH) database. Literature-based selection prioritized established markers from previous transcriptomic studies of the PBN (*47, 48*). Differential search was conducted within the Allen Brain Atlas ISH portal (https://mouse.brain-map.org) using the ‘Parabrachial nucleus’ as the target structure and ‘grey matter’ as the contrast structure. An expression threshold of 5 was applied to ensure robust signal-to-noise ratios during imaging. The final panel integrated these enriched candidates to allow for high-resolution spatial phenotyping of PBN subpopulations.

#### Tissue processing for MERFISH

Brain tissues were processed following a fresh-frozen protocol optimized for the MERSCOPE 1.0 platform (Vizgen, USA). Mice were euthanized by CO_2_ inhalation followed by rapid decapitation. Collected brains were immediately embedded in Optimal Cutting Temperature (OCT) compound on dry ice and stored at −80 °C. Prior to sectioning, tissues were equilibrated at −20 °C within the cryostat for 1 h. Serial 10-μm coronal sections were collected onto Vizgen MERSCOPE Standard Slides (PN 20400001) once the PBN region was reached. Sections were allowed to adhere to the slides and stabilize at −20 °C for an additional 1 h before downstream processing.

Tissue sections were fixed with cold nuclease-free paraformaldehyde for 30 min at room temperature, followed by two washes in PBS and overnight permeabilization in 70% ethanol at 4 °C. Following permeabilization, slides were washed with Sample Prep Wash Buffer (PN 20300001) and incubated in Formamide Wash Buffer (PN 20300002) at 37 °C for 30 min. The MERSCOPE Gene Panel Mix was then applied, and encoding probe hybridization was performed at 37 °C for 36 h. After hybridization, sections were washed twice in Formamide Wash Buffer at 47 °C for 30 min, followed by a brief treatment with Sample Prep Wash Buffer. For gel embedding, a mixture containing Gel Embedding Premix (PN 20300004), 10% ammonium persulfate (90982, Sigma-Aldrich, USA), and N,N,N′,N′-tetramethylethylenediamine (T7024, Sigma-Aldrich, USA) was applied to the sections using a Gel Slick (50640, Lonza, USA)-treated coverslip and polymerized for 1.5 h. Tissue clearing was performed overnight at 37 °C using Clearing Premix (PN 20300003) supplemented with Proteinase K. Following clearing, samples were washed twice with Sample Prep Wash Buffer and stained with DAPI/PolyT Staining Reagent for 15 min. After a final series of washes with Formamide and Sample Prep buffers, slides were loaded into the MERSCOPE Flow Chamber for imaging. Data were acquired at 20× and 63× magnification to facilitate both regional identification and subcellular transcript localization.

#### MERFISH data processing

Raw MERFISH imaging data were processed using the MERSCOPE analysis pipeline, which included transcript decoding and cell segmentation. Cell boundaries were defined using a Watershed segmentation algorithm based on DAPI and PolyT signals. Decoded transcripts were subsequently assigned to individual cells to generate a cell-by-gene expression matrix.

Downstream analysis was performed using custom Python scripts and the SCANPY (*49*) framework. To ensure high-quality data, cells were filtered based on the following criteria: a spatial volume between 30 and 2000 μm³, a minimum of 10 total transcripts per cell, and fewer than 10 transcripts assigned to “blank” control genes. Blank control probes were then removed from the expression matrix. The resulting filtered expression matrices were concatenated, normalized, and log-transformed for clustering and visualization (*50*). Following feature selection and scaling, dimensionality reduction was performed. To account for batch effects across samples, dataset integration was executed using the Harmony algorithm (*51*). A neighborhood graph was then constructed in the integrated latent space, and the Leiden community detection algorithm (*52*) was applied to partition cells into transcriptionally distinct clusters. To characterize the resulting cell populations, cluster-specific marker genes were identified using the Wilcoxon rank-sum test within Scanpy to rank differentially expressed genes. For anatomical comparisons, segmented cells were spatially annotated to distinct parabrachial subnuclei, specifically the dorsal lateral (PBdl) and external lateral (PBel) subdivisions, based on spatial coordinates and corresponding DAPI architecture. Differentially expressed gene analysis between the PBdl and PBel subregions was conducted using a Wilcoxon rank-sum test to generate log_2_-fold changes and corresponding P values.

#### Opioid receptor expression ratio analysis

To evaluate the relative balance of opioid receptor expression at single-cell resolution, an expression ratio of *Oprd1* to *Oprm1* was calculated for each cell. This analysis was performed on linear (non-log-transformed) normalized counts, independently of the log-transformed matrix used for clustering. Cells were restricted to those with non-zero *Oprm1* counts, as the ratio is undefined for cells lacking a denominator; of 10,164 PBel and PBdl neurons passing quality control, 1,869 were retained (780 of 2,856 PBel, 27.3%; 1,089 of 7,308 PBdl, 14.9%).

Counts were library-size normalized per cell (scanpy.pp.normalize_total), with each cell scaled so that its total counts equaled the median total counts across cells, and the ratio *Oprd1*/(*Oprm1* + 1 × 10⁻⁹) was computed on this linear scale. The 1 × 10⁻⁹ term served only as a numerical safeguard against division by zero and had no appreciable effect on any computed value, as all retained cells had *Oprm1* > 0. A log1p transform (numpy.log1p; the natural logarithm of 1 + x) was then applied once, to the ratio itself, such that the quantity plotted and tested is log1p(*Oprd1/Oprm1*). Because the numerator and denominator share the same per-cell scaling factor, the ratio is invariant to library-size normalization and is identical to that computed from raw counts. Cells with zero *Oprd1* counts take a value of 0 and were retained in the analysis. Statistical comparisons of this log1p ratio between PBel and PBdl were performed using a two-sided Mann–Whitney U test, with the individual cell as the unit of analysis; Control comprised 1,869 neurons from 7 mice.

Spatial mapping of cell identities, target transcripts, and computed expression ratios were visualized by plotting the decoded physical x–y coordinates of transcripts and segmented cell centroids. Representative histological and spatial transcriptomic images were exported using the MERSCOPE Visualizer software (Vizgen).

##### *Ex-vivo* calcium imaging

For functional characterization, mice were anesthetized with isoflurane and decapitated for rapid brain extraction. Chilled, oxygenated (95% O_2_, 5% CO_2_) cutting solution (230.0 mM sucrose, 21.0 mM NaHCO_3_, 1.0 mM NaH_2_PO_4_, 2.5 mM KCl, 1.0 mM CaCl_2_, 5.0 mM MgCl_2_, and 25.0 mM glucose) was used during brain slice preparation. Coronal slices containing the PBL were sectioned at 250 μm using a vibratome (VT 1200S, Leica, Germany). Slices were incubated in artificial cerebrospinal fluid (aCSF; 124 mM NaCl, 2.5 mM KCl, 26.2 mM NaHCO_3_, 1.2 mM NaH_2_PO_4_, 13 mM glucose, 2 mM MgSO_4_, and 2 mM CaCl_2_) at 32 °C for 30 min for initial recovery, followed by at least 60 min at room temperature (22–24 °C) prior to recording.

For imaging, slices were transferred to a recording chamber mounted on a motorized stage controlled by a PatchPad manipulator (S-UI-3300, Scientifica, UK). During imaging, slices were perfused with aCSF at 2 mL/min, with the temperature maintained at 32 °C via a temperature controller (TC-324C, Warner Instruments, USA). Following initial field-of-view positioning with a 4× objective (PLN4X, Olympus, Japan), GCaMP-mediated calcium dynamics were captured using a 40× water-immersion objective lens (LUMPLFLN40XW, Olympus, Japan) and a sCMOS camera (Prime95B, Teledyne Photometrics, USA). Imaging was controlled via Micro-Manager-1.4 (*53*) with images acquired at 1-s intervals and 10 ms exposure. Fluorescence was excited using a 473 nm LED (pE-4000, CoolLED, UK). To isolate specific signaling components, the following pharmacological agents were bath-applied: DAMGO (1 μM, sc-391800, ChemCruz, USA), CNQX (10 μM, sc-203003A, ChemCruz, USA), bicuculline (10 μM, sc-203528, ChemCruz, USA), DL-AP5 (50 μM, sc-361169, ChemCruz, USA), tetanus toxin (0.5 μM, 14964, Cayman Chemical, USA), and D24M (1 μM). Postacquisition image analysis was performed using Fiji (ImageJ) (*54*).

Regions of interest (ROIs) were delineated over the somata of visually identified active neurons to extract calcium transients. Raw fluorescence intensity values were subsequently normalized to Z-scores relative to the mean and standard deviation of the pre-treatment baseline recording period. To classify functional responses to DAMGO application, the mean Z-score during the treatment window was calculated for each ROI. Neurons were categorized as increased (Z > 2), decreased (Z < -2), or between (−2 ≤ Z ≤ 2).

##### *Ex-vivo* electrophysiology

Mice were anesthetized with isoflurane and the vascular system was perfused with ice-cold cutting solution (75.0 mM sucrose, 87.0 mM NaCl, 25.0 mM NaHCO_3_, 1.25 mM NaH_2_PO_4_, 2.5 mM KCl, 0.5 mM CaCl_2_, 7.0 mM MgCl_2_, 25.0 mM glucose, 5.0 mM ascorbic acid and 3.0 mM pyruvic acid, bubbled with 95% O_2_ and 5% CO_2_). Mice were decapitated, and brains were quickly removed and chilled in ice-cold cutting solution. Coronal slices containing the VTA (200 µm) were cut using a VT 1200S Vibratome (Leica, Germany) and transferred to a storage chamber containing artificial cerebrospinal fluid (aCSF; 124 mM NaCl, 2.5 mM KCl, 26.2 mM NaHCO_3_, 1.2 mM NaH_2_PO_4_, 13 mM glucose, 2 mM MgSO_4_ and 2 mM CaCl_2_, at 32 °C, pH 7.4, bubbled with 95% O_2_ and 5% CO_2_). After recovery for 30 min at 32 °C, slices were transferred to room temperature (22–24 °C) for at least 60 min before use. Slices were transferred into the recording chamber and perfused with aCSF at a flow rate of 2 mL/min. The temperature of the aCSF was controlled at 32 °C by a TC-324C temperature controller (Warner Instruments, USA). CTB-555-positive cells were visualized with 3GR channel epifluorescence illumination with a Scientifica SliceScope Pro (Scientifica, UK). For light evoked current, 4 ms blue light pulse was emitted from a collimated 473 nm light 595 emitting diode (pE-300, CoolLED, UK) under the control of an Axon-Digidata 1440A Data Acquisition System and pClamp 10 software (Molecular Devices, USA). To record oEPSC and oIPSC, cells were voltage-clamped at -70 and 0 mV with internal solution (CsMeSO_3_ 130 mM, CsCl 5 mM, HEPES 10 mM, MgCl_2_ 2.5 mM, EGTA 0.6 mM, Sodium phosphocreatine 10 mM, Na_2_ATP 4 mM and Na_3_GTP 0.4 mM, pH 7.23, 285 mOsm) which was modified so that the reverse chloride potential was at -70mV to separate EPSC and IPSC. For cell attached experiment, the internal solution was filtered aCSF. All oEPSCs were recorded in the presence of picrotoxin (100 µM, Cat. 1128, Tocris, UK). AMPA-mediated EPSCs were blocked by bath application of CNQX (10 μM, Cat. 0190, Tocris, UK). Quantitation was performed with the Clampfit module in the pClamp 10 software. Whole-cell and cell-attached patch-clamp electrophysiological recording was performed with Multiclamp 700B amplifiers (Molecular Devices). Signals were filtered at 10 kHz and digitized at 20 kHz with Digidata 1550B (Molecular Devices). Access resistance was monitored during recording. Recordings were discontinued if access resistance exceeded 30 MΩ or changed by more than 20%.

#### Immunohistochemistry

For immunohistochemistry, tissue sections were incubated with 4% normal serum (donkey or goat; depending on the secondary antibody’s host) with 0.2% Triton X-100 in PBS (PBST-blocking solution) for 1 h at room temperature, and then primary antibodies (anti-TH, 1:1000, AB152, Millipore, USA; anti-Mu-Delta opioid receptor heteromer, 1:500, EMS007, KeraFast, USA; anti-Cre, 1:500, 257-003, Synaptic Systems, Germany) were added and incubated at 4 °C for 24 h. The following day, after rinsing the tissues with PB, sections were incubated with secondary antibodies (Cy3-conjugated Donkey anti-rabbit, 1:1000; Alexa 488, or 647-conjugated goat anti-rabbit, 1:1000) for 2 h at room temperature. After the reaction, tissues were washed three times with 0.1 M PB buffer for 10 min and mounted on slides.

#### Imaging

Images for histological confirmation were taken using either a BZ-X710 all-in-one fluorescence microscope with BZ-X Viewer software under 4×/0.20 and 20×/0.45 NA objective lenses (Keyence, Japan), or a Zeiss Axio Zoom.V16 fluorescence zoom microscope equipped with a PlanApo Z 0.5×/0.125 FWD 114 mm objective. Images were acquired with a Zeiss Axiocam 503 mono CCD camera (Zeiss, Germany).

For quantitative analysis of immuno-puncta representing mu–delta heterodimers, images were acquired using a confocal microscope (FV1000, Olympus, Japan) equipped with a 40×/1.30 UPlanFL N oil-immersion objective. For quantification, all images were processed using identical gain and exposure settings.

#### Immuno-puncta assay

Immunolabeled tissues were imaged using a 40× objective on a confocal microscope with consistent acquisition settings. Images were processed using the Color Threshold and Analyze Particles function in ImageJ (Ver. 1.54g, NIH, USA). The number of puncta that exceeded a predefined intensity threshold was divided by the region-of-interest (ROI) area (µm^2^) to calculate the puncta density (n/µm^2^). Puncta colocalization with soma was validated by inspecting the x-, y-, and z-axis orthogonal projections generated by the confocal microscope manufacturer’s software, which display each channel’s signal distribution and confirm whether puncta were located within or across the soma boundary.

#### Fentanyl self-administration

For catheter surgery, mice were implanted with chronic indwelling silicone catheters into the jugular vein as previously described (*55*). To prevent damage to the surgical site, animals were housed individually following surgery. Postoperative analgesia was provided with ketoprofen (5 mg/kg, s.c.) on the day of surgery and for the three subsequent days. Animals were allowed a 7-day recovery period prior to the commencement of behavioral testing. Throughout the recovery phase and the duration of the self-administration experiments, catheters were flushed daily with sterile saline containing heparin (130 U/ml) and gentamicin (8 µg/ml) to maintain patency. At the end of all experimental procedures, catheter patency was verified via intravenous infusion of a ketamine/xylazine mixture (100 and 14 mg/kg, respectively). Only animals exhibiting a loss of muscle tone and sedation within 3 s were considered to have functional catheters and included in the analysis.

Behavioral experiments were conducted in the same operant conditioning chambers used for oICSS. Before fentanyl self-administration, mice were trained to press a lever for food pellets during 1-h sessions until they reached a criterion of 40 presses within a session. For fentanyl self-administration (Item No. 22659, Cayman, USA), mice were connected to a pump-driven syringe (PHM-210, Med Associates Inc., USA) and underwent daily 2-h sessions for 9 consecutive days. The reinforcement schedule was progressively increased from fixed-ratio 1 (FR1) for the first 2 days to FR3 for the next 3 days and FR5 for the remaining 4 days. Active lever presses resulted in the intravenous delivery of fentanyl (2.5 µg/kg per infusion), while inactive lever presses had no programmed consequences. Each infusion was followed by a 10-s timeout period, during which both levers were retracted and the house light was extinguished.

For chemogenetic experiments, DCZ (0.03 mg/kg) was administered intravenously via the indwelling catheter 10 min prior to the start of each session, with fentanyl delivery remaining contingent upon active lever presses.

For D24M experiments, mice underwent the same 9-day fentanyl self-administration procedure described above, followed by 5 consecutive days of extinction. During extinction sessions, mice were placed in the same operant conditioning chambers with both levers available, but fentanyl was withheld such that active lever presses no longer resulted in drug delivery. D24M (1 nmol in 1 µl over 30 sec) was administered bilaterally via intracranial cannulas 10 min prior to each session, either during acquisition (D24M^Acq^) or extinction (D24M^Ext^). Control mice received aCSF (1 µl over 30 sec) throughout the sessions. Active and inactive lever presses were recorded throughout all sessions.

All controlled substances were obtained, stored, and utilized in strict accordance with the guidelines and regulations established by the IACUC of the Salk Institute for Biological Studies and relevant regulatory authorities.

#### Statistics

Quantifications of fiber photometry, optogenetics, chemogenetics, behavior assays, and electrophysiology are described in the corresponding sections of text and methods. All data are presented as mean ± SEM. Data were analyzed using Student’s t tests, Mann–Whitney U tests, mixed-effects models, chi-square contingency tests, one-way ANOVA with Tukey’s post hoc comparisons, or two-way ANOVA with Šídák post hoc comparisons. All statistical analyses were performed with Prism 6 (GraphPad Software Inc., USA). Statistical significance was defined as follows: ns, not significant; *, *p < 0.05*; **, *p < 0.01*; ***, *p < 0.001*; ****, *p < 0.0001*. Full details of statistical analyses are provided in table S1.

## Acknowledgments

We thank the Han lab members for the critical discussion of the paper. We thank Drs. P. Kosuri, and Y. Liu for their valuable advice on the initial design of the gene panels and subsequent data analysis. We thank Dr. K.-F. Lee for sharing confocal microscope.

## Funding

National Institute on Drug Abuse grant 5R01DA056658 (SH) Clayton Foundation grant (SH)

Brain Research Foundation Seed Grant (SH)

South Korean National Research Foundation grant RS-2023-00245060 (HJK)

## Author contributions

Conceptualization: SH, MY, HJK

Methodology: HJK, GHP, SJK, MY, RP, JMS, SH

Investigation: HJK, GHP, SJK, MY

Visualization: SH, HJK, GHP, SJK, MY

Funding acquisition: SH, HJK

Project administration: SH

Supervision: SH

Writing – original draft: SH, HJK, GHP, SJK, MY Writing – review & editing: SH, HJK, GHP, SJK

## Competing interests

Authors declare that they have no competing interests.

## Data, code, and materials availability

All data except the MERFISH dataset are available in the main text or the supplementary materials. The MERFISH dataset is available from the corresponding author upon request.

Supplementary Materials Materials and Methods Figs. S1 to S6

---

**Fig. S1.**
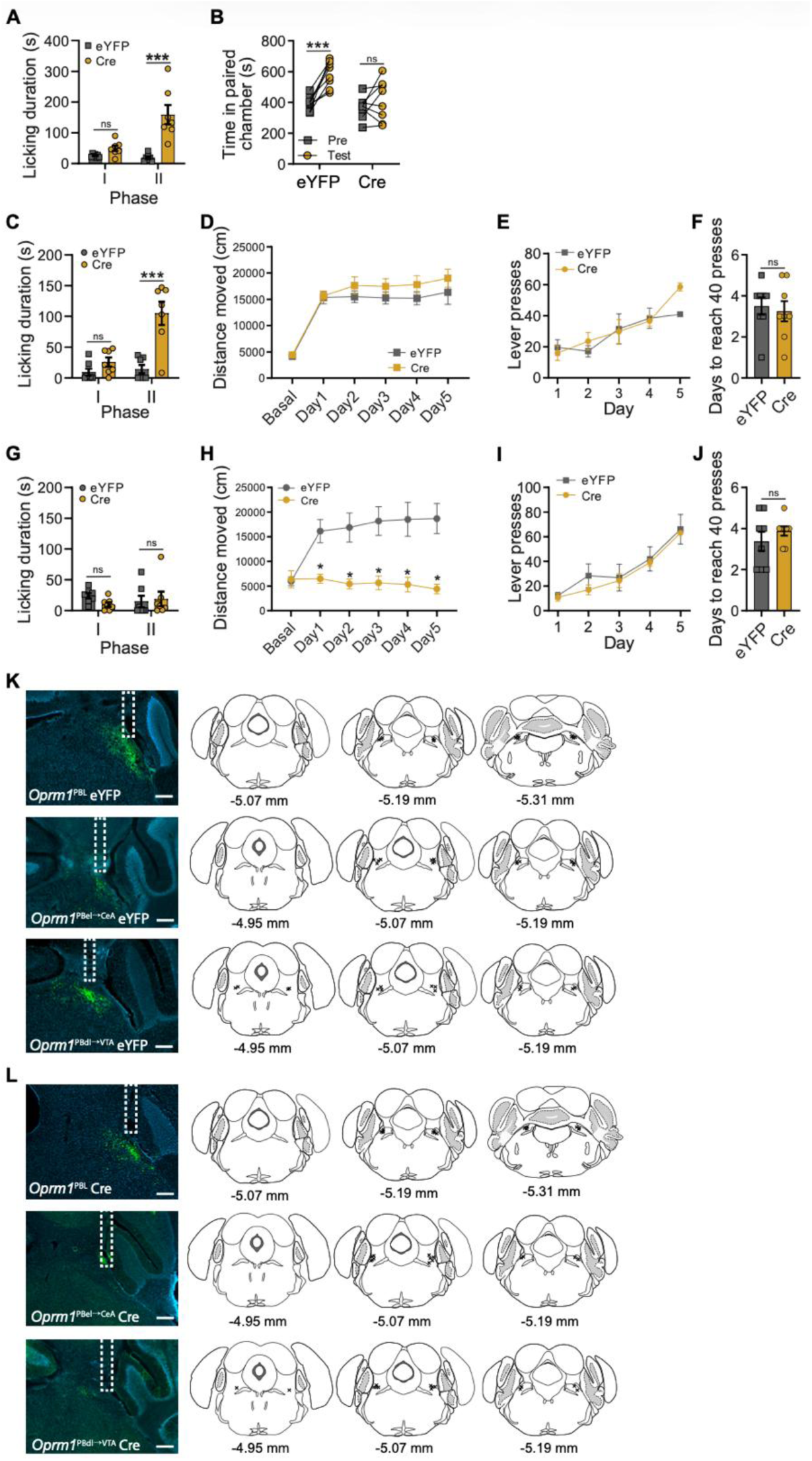
Behavioral characterization of projection-specific *Oprm1* knockout mice. **(A)** Nocifensive licking duration during phases I and II of the formalin assay following whole-PBL deletion of *Oprm1* (related to Fig. 1B). **(B)** Time spent in the morphine-paired chamber before (Pre) and after (Test) conditioned place preference following 5 days of conditioning with morphine (20mg/kg, i.p.; n = 8 mice per group). **(C)** Nocifensive licking duration during phases I and II of the formalin assay following *Oprm1* deletion in PBel→CeA neurons (related to Fig. 1I). **(D-F)** Behavioral characterization of PBel→CeA *Oprm1* conditional knockout (Cre) and eYFP control mice (related to Fig. 1, H to K): total distance moved during a 5-day morphine challenge (D); lever presses during food-reinforced operant training (E); and days required to reach the training criterion (F; 40 lever presses). **(G)** Nocifensive licking duration during phases I and II of the formalin assay following *Oprm1* deletion in PBdl→VTA neurons (related to Fig. 1M). **(H-J)** Behavioral characterization of PBdl→VTA *Oprm1* conditional knockout (Cre) and eYFP control mice (related to Fig. 1, L to O): total distance moved during a 5-day morphine challenge (H); lever presses during food-reinforced operant training (I); and days required to reach the training criterion (J; 40 lever presses). **(K and L)** Representative images of viral expression with cannula placements (dashed outlines) and atlas schematics showing cannula tip locations across mice in eYFP control (K) and Cre-expressing conditional knockout (L) mice for whole-PBL, PBel→CeA, and PBdl→VTA population targeting. Scale bars, 500 μm. Data are mean ± SEM. Two-way repeated measures ANOVA (A–D, G–I), mixed-effects model (E, I) with Šídák’s post hoc test, and two-tailed Mann-Whitney *U* tests (F, J) were used for statistical analysis. Sample sizes and details of statistical analyses are provided in table S1.

**Fig. S2.**
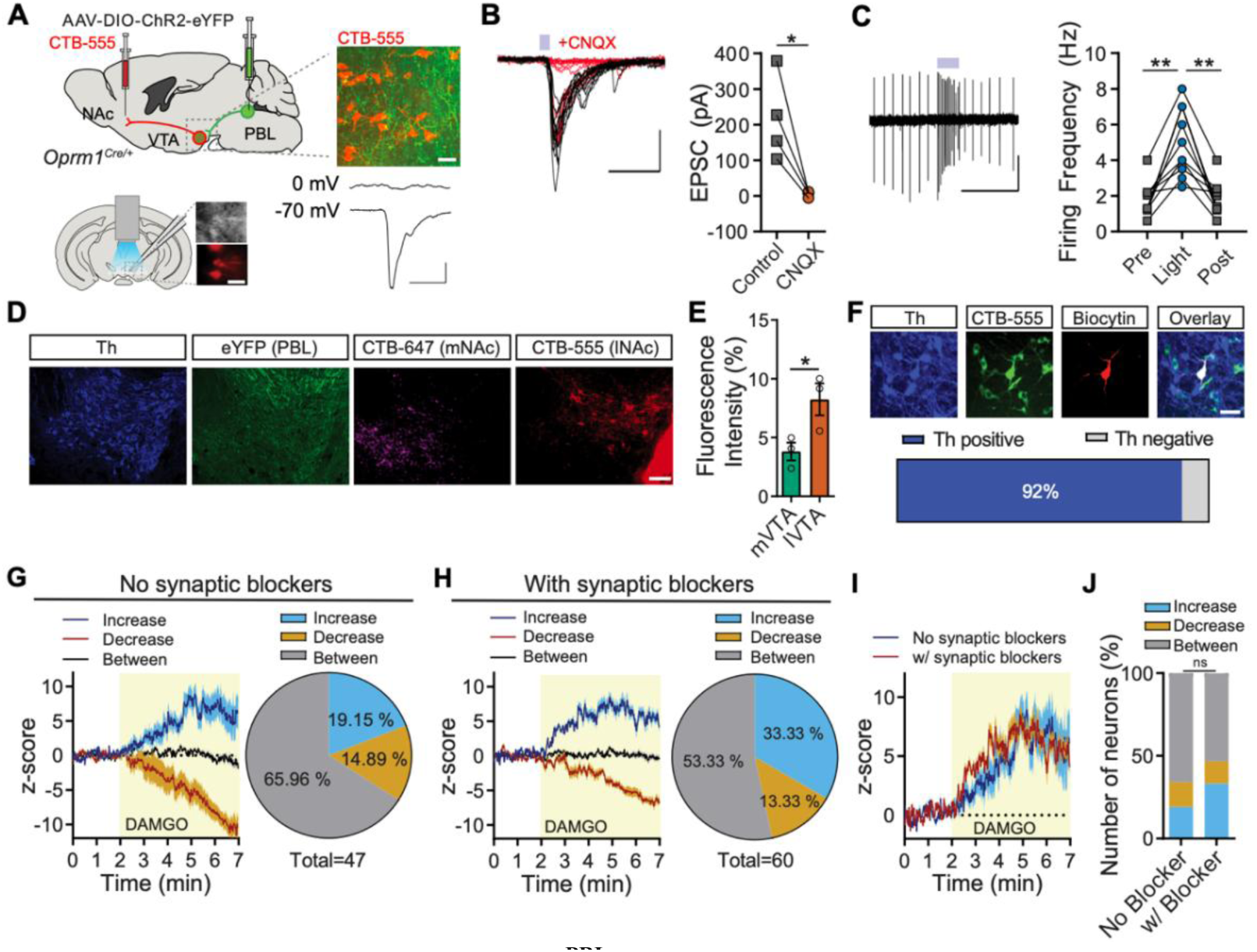
Synaptic connectivity between *Oprm1*^PBL^ terminals and VTA DA neurons. **(A)** Schematic showing Cre-dependent expression of ChR2 in *Oprm1*^PBdl→VTA^ terminals and retrograde labeling of nucleus accumbens (NAc)-projecting VTA neurons with CTB-555. A representative image of labeled terminals and neurons. Below, schematic of whole-cell recordings from NAc-projecting VTA neurons with photostimulation of *Oprm1*^PBL→VTA^ terminals and example traces of light-evoked synaptic currents recorded at −70 mV and 0 mV. Scale bars, 20 μm (top) and 10 ms, 50 pA (bottom). **(B)** Example traces and quantification of optically evoked excitatory postsynaptic currents (oEPSCs) before (black traces) and after perfusion (red traces) with CNQX (10 μM) (*n* = 4 neurons) during 30 consecutive stimulations. oEPSCs were recorded in the presence of picrotoxin (100 μM). Scale bar, 10 ms, 50 pA. **(C)** Example cell-attached recordings and quantification of firing frequency before, during, and after photostimulation of *Oprm1*^PBL→VTA^ terminals in VTA neurons (*n* = 10 neurons). **(D)** Representative images showing *Oprm1*^PBL→VTA^ terminals in medial and lateral VTA labeled with retrograde tracers injected into medial NAc (mNAc; CTB-555) and lateral NAc (lNAc; CTB-647). Blue, TH; green, eYFP. **(E)** Quantification of eYFP fluorescence intensity in medial VTA (mVTA) and lateral VTA (lVTA) (*n* = 3 mice). **(F)** Representative images of TH immunostaining in biocytin-filled patched neurons and quantification of the proportion of TH-positive cells among recorded neurons. **(G-J)** DAMGO-induced calcium responses in PBdl→VTA neurons projection-specifically labeled with GCaMP6s from wildtype (WT) mice: average calcium traces and pie chart showing responses during DAMGO (1 μM) application without synaptic blockers (G; 47 neurons from 6 mice); average calcium traces and pie chart showing responses during DAMGO (1 μM) application in the presence of synaptic blockers (TTX 500 nM, bicuculline 10 μM, CNQX 10 μM, DL-AP5 50 μM) (H; 60 neurons from 6 mice); average calcium traces and pie chart showing increased activity during DAMGO application in recordings performed with and without synaptic blockers (I); and quantification of the proportions of neurons with increased, decreased, or unchanged activity during DAMGO application under the two recording conditions (J). Data are mean ± SEM. Two-tailed paired t tests (B, E), one-way repeated-measures ANOVA with Tukey’s post hoc test (C), and a chi-square contingency test (J) were used for statistical analysis. Details of statistical analyses are provided in table S1.

**Fig. S3.**
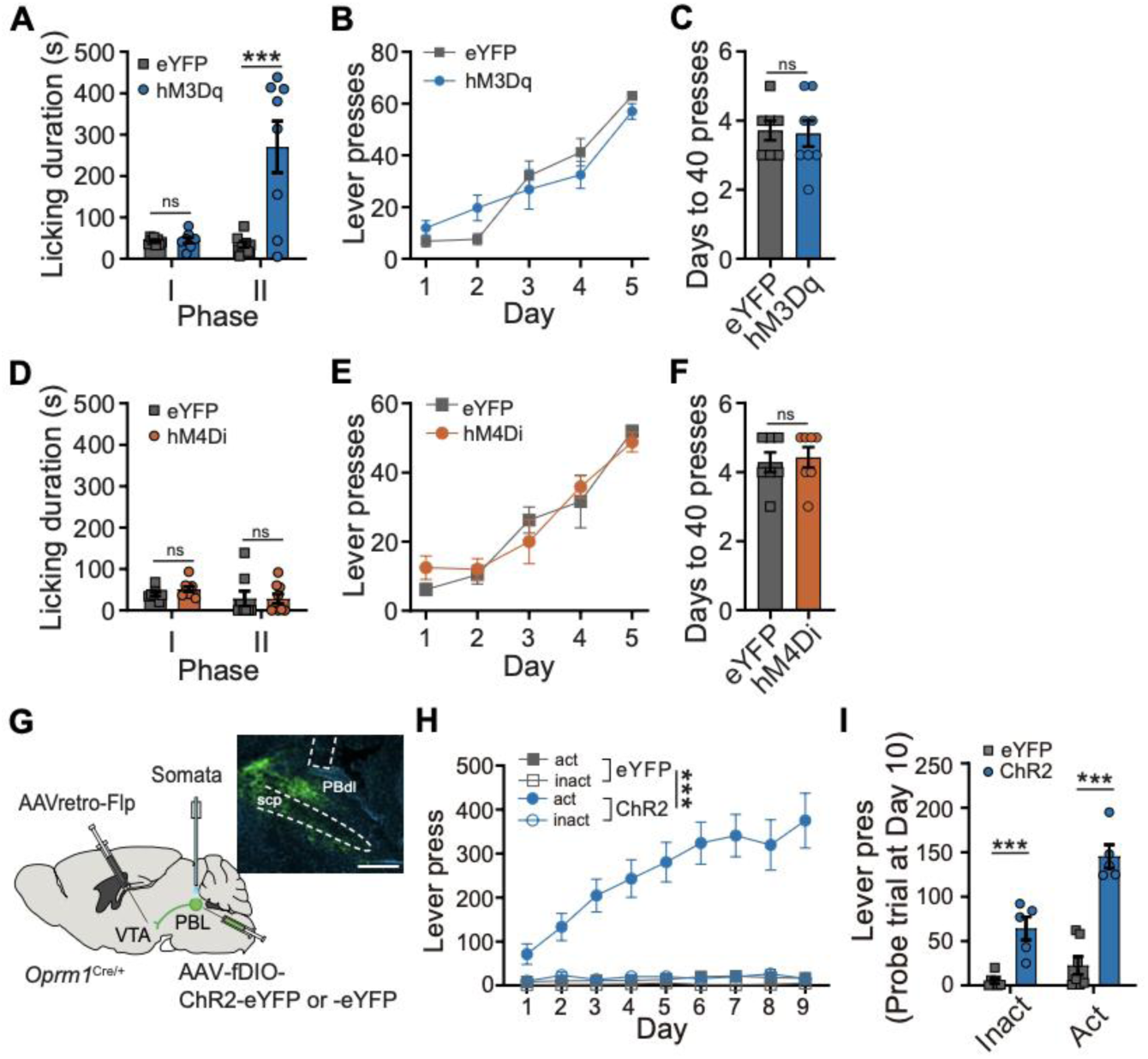
Chemogenetic and optogenetic modulation of parabrachial projection neurons. (A-C) Behavioral characterization following chemogenetic activation of *Oprm1*^PBel→CeA^ neurons (related to Fig. 3, A to D): nocifensive licking duration during phases I and II of the formalin assay (A); lever presses across food-reinforced operant training days (B); and days required to reach the training criterion (C; 40 lever presses). **(D-F)** Behavioral characterization following chemogenetic inhibition of *Oprm1*^PBdl→VTA^ neurons (related to Fig. 3, E to H): nocifensive licking duration during phases I and II of the formalin assay (D); lever presses across food-reinforced operant training days (E); and days required to reach the training criterion (F; 40 lever presses). **(G)** Schematic of optogenetic activation of the PBL→VTA pathway with a representative image showing ChR2-eYFP expression in the PBdl. Scale bar, 500 μm. **(H)** Optogenetic intracranial self-stimulation showing active and inactive lever presses across training days. Each active lever press triggered 3 s of photostimulation (10 Hz), followed by a 5-s timeout. Inactive lever presses had no programmed consequences. **(I)** Active and inactive lever presses during a probe test performed without photostimulation after training. Data are mean ± SEM. Two-way repeated measures ANOVA (A, D, H, I) and mixed-effects model (B, E) with Šídák’s post hoc test, and two-tailed Mann-Whitney *U* tests (C, F) were used for statistical analysis. Details of statistical analyses are provided in table S1.

**Fig. S4.**
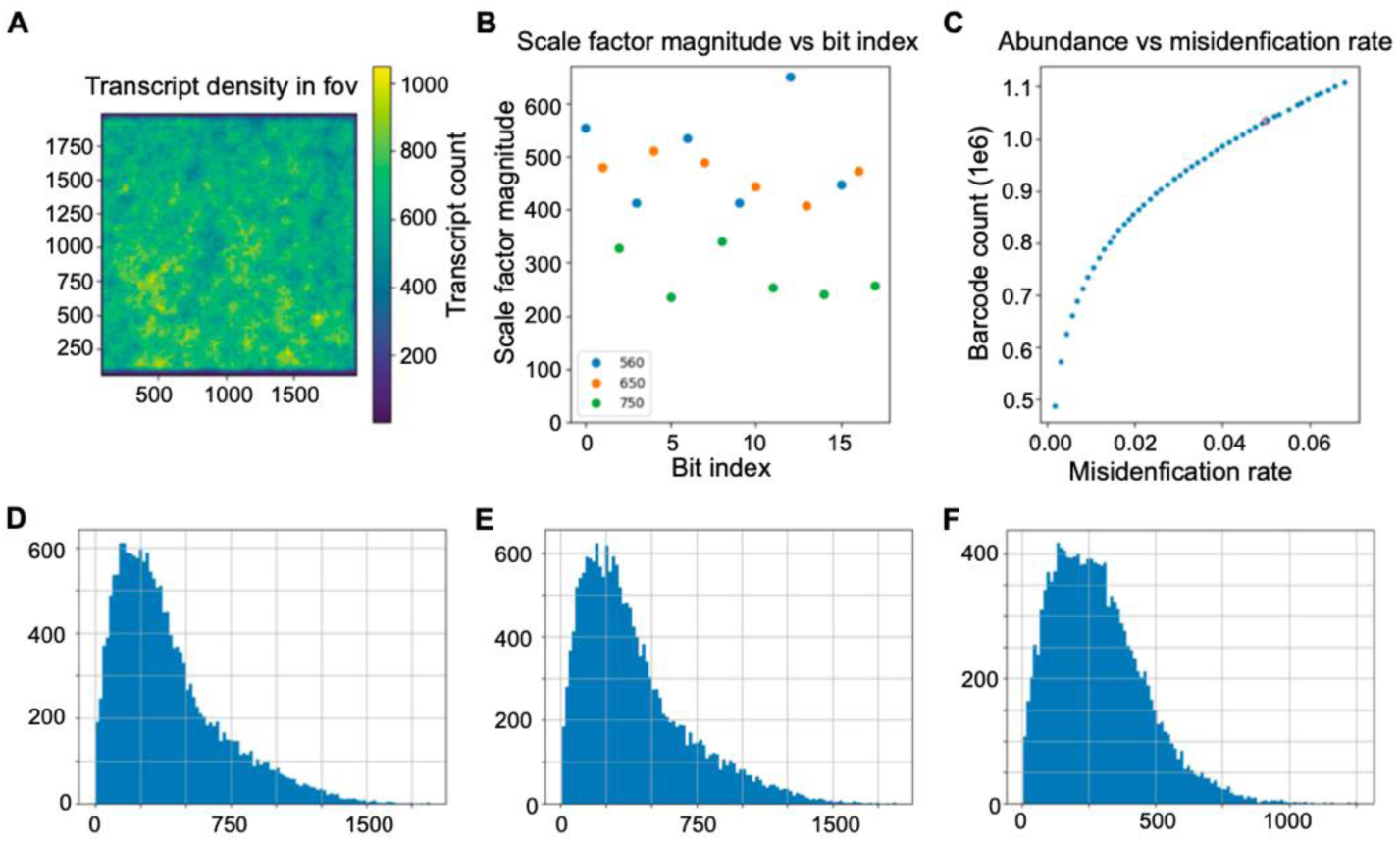
Quality control metrics for MERFISH spatial transcriptomics. **(A)** Spatial transcript density map within a representative field of view (FOV). Color scale indicates transcript counts per spatial bin. **(B)** Scale factor magnitude plotted against bit index for the three optical readout channels (560 nm, blue; 650 nm, orange; 750 nm, green). **(C)** Total decoded barcode abundance plotted as a function of the estimated misidentification rate. **(D**–**F)** Frequency histograms showing transcript density distributions during sequential quality control filtering of segmented cells. Cells were filtered based on spatial volume (30–2000 μm³) (D), minimum transcript count (>10 transcripts per cell) (E), and exclusion of cells with high blank-gene signal (<10 blank transcripts per cell) (F).

**Fig. S5.**
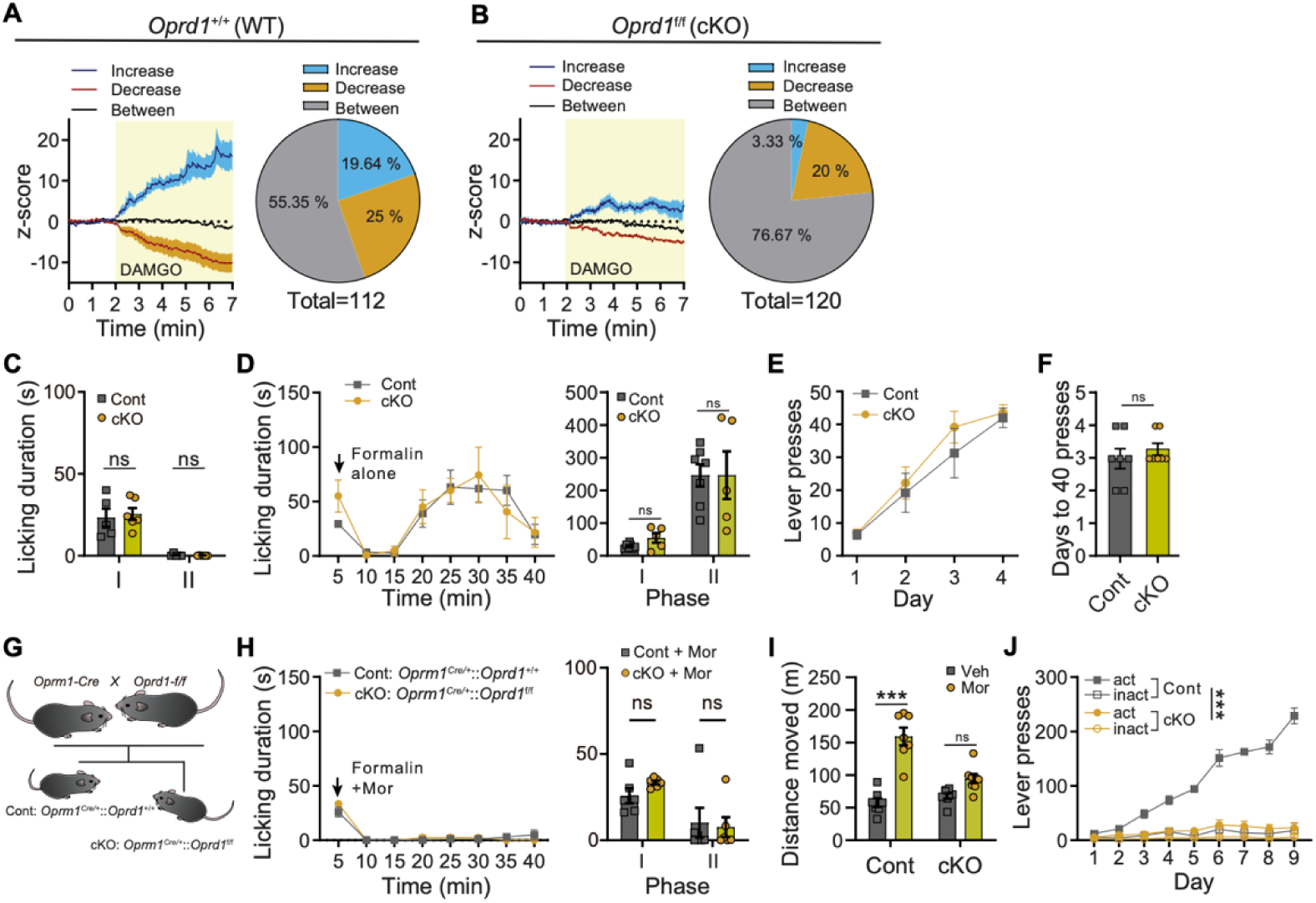
DAMGO responses in PBdl→VTA neurons and behavioral characterization of *Oprm1*^Cre/+^::*Oprd1*^f/f^ conditional knockout mice. (A and B) Comparison of DAMGO-induced calcium responses between WT and projection-specific *Oprd1* conditional knockout (cKO) PBdl→VTA neurons (related to Fig 5, D to G): average calcium traces and pie chart showing responses to DAMGO (1 μM) in WT mice (A; n = 3 mice); and corresponding response in cKO mice (B; n = 4 mice). Neurons were classified as increased (z-score > 2), decreased (z-score < −2), or unchanged. **(C–F)** Behavioral characterization of control mice and mice with conditional deletion of *Oprd1* in PBdl→VTA neurons (related to Fig. 5, H to J): nocifensive licking duration during phases I and II of the formalin assay after morphine administration (C); in the absence of morphine (D); lever presses across food-reinforced operant training days (E); and days required to reach the training criterion (F; 40 lever presses). (**G-J**) Genetic strategy and behavioral characterization following conditional deletion of *Oprd1* in *Oprm1*-expressing neurons: crossing *Oprd1*ᶠ/ᶠ mice with *Oprm1*ᶜʳᵉ mice (G); formalin assay with morphine administration (H; both groups: n = 6 mice); open field locomotion following saline or morphine injection (I; Cont, n = 7; cKO, n = 8 mice); fentanyl self-administration showing active and inactive lever presses across training days (J; Cont, n = 3; cKO, n = 6 mice). Data are mean ± SEM. Two-way repeated-measures ANOVA (C, D, H to J), mixed-effects model with Šídák’s post hoc test (E), and two-tailed Mann–Whitney *U* test (F) were used for statistical analysis. Details of statistical analyses are provided in table S1. Details of statistical analyses are provided in table S1.

**Fig. S6.**
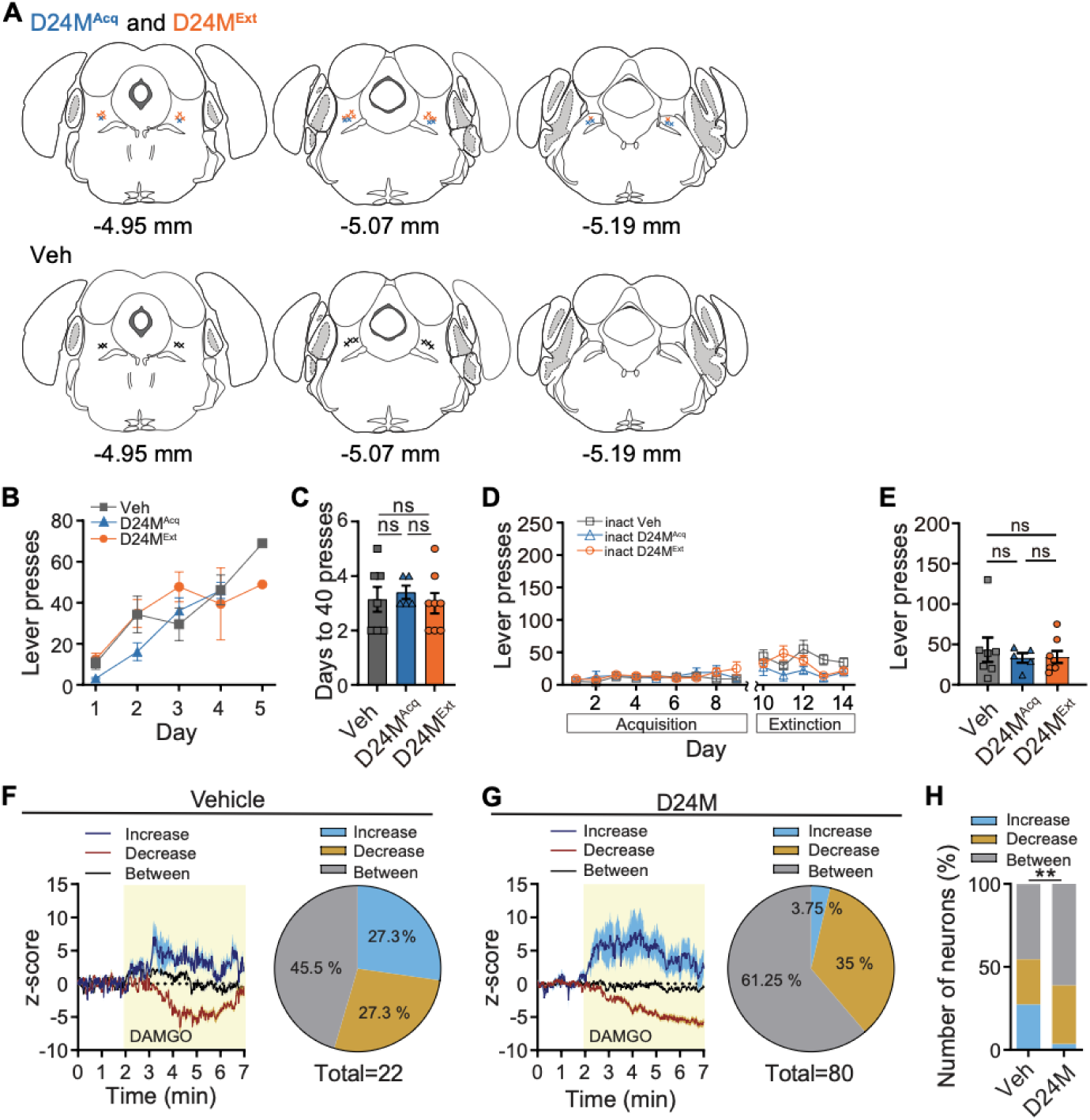
Effects of MOR–DOR antagonist on PBdl→VTA neuron responses. **(A)** Representative cannula placements in the parabrachial nucleus (PBL) for mice receiving D24M or vehicle infusion (related to Fig. 6). **(B)** Food-reinforced operant training showing lever presses across training days in mice receiving vehicle or D24M infusion. **(C)** Days required to reach the training criterion (40 lever presses) in mice receiving vehicle or D24M infusion. **(D)** Inactive lever presses during fentanyl self-administration and subsequent extinction sessions (related to Fig. 6B). **(E)** Inactive lever presses during a probe test conducted 2 weeks after the final extinction session (related to Fig. 6C). **(F)** Average calcium traces and pie chart showing responses of PBdl→VTA neurons during DAMGO (1 μM) application in vehicle-treated slices (*n* = 2 mice). Neurons were classified as increased (z-score > 2), decreased (z-score < −2), or unchanged. **(G)** Average calcium traces and pie chart showing responses of PBdl→VTA neurons during DAMGO (1 μM) application in slices treated with D24M (1 μM) (*n* = 4 mice). **(H)** Quantification of the proportions of neurons showing increased, decreased, or unchanged activity during DAMGO application in vehicle and D24M conditions. Data are mean ± SEM. Mixed-effects model with Šídák’s post hoc test (B), Kruskal-Wallis test (C), two-way repeated measures ANOVA (D), one-way ANOVA with Tukey’s post hoc test (E), and chi-square contingency test (H) were used for statistical analysis. Details of statistical analyses are provided in table S1.

**Table S1.**
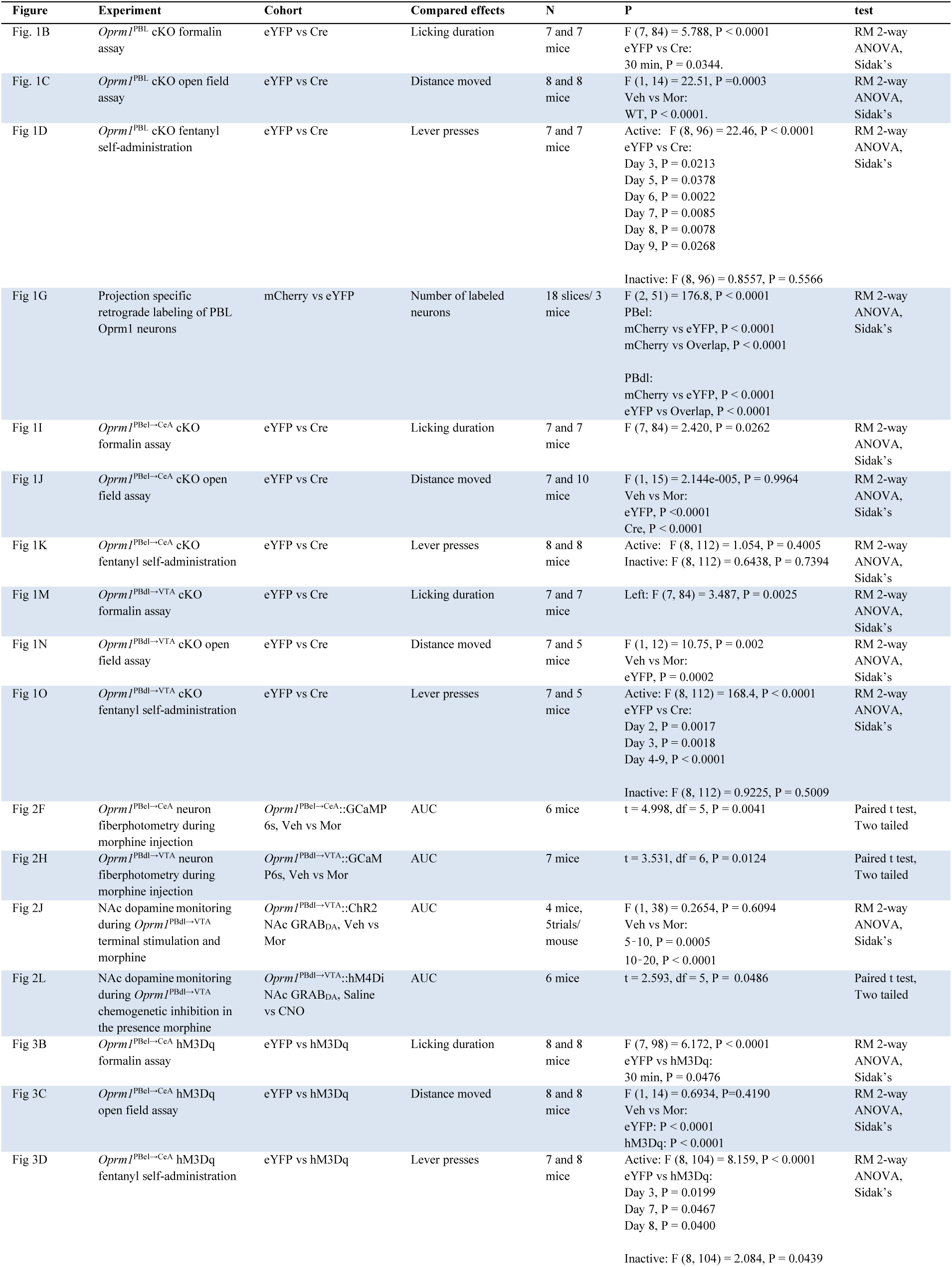
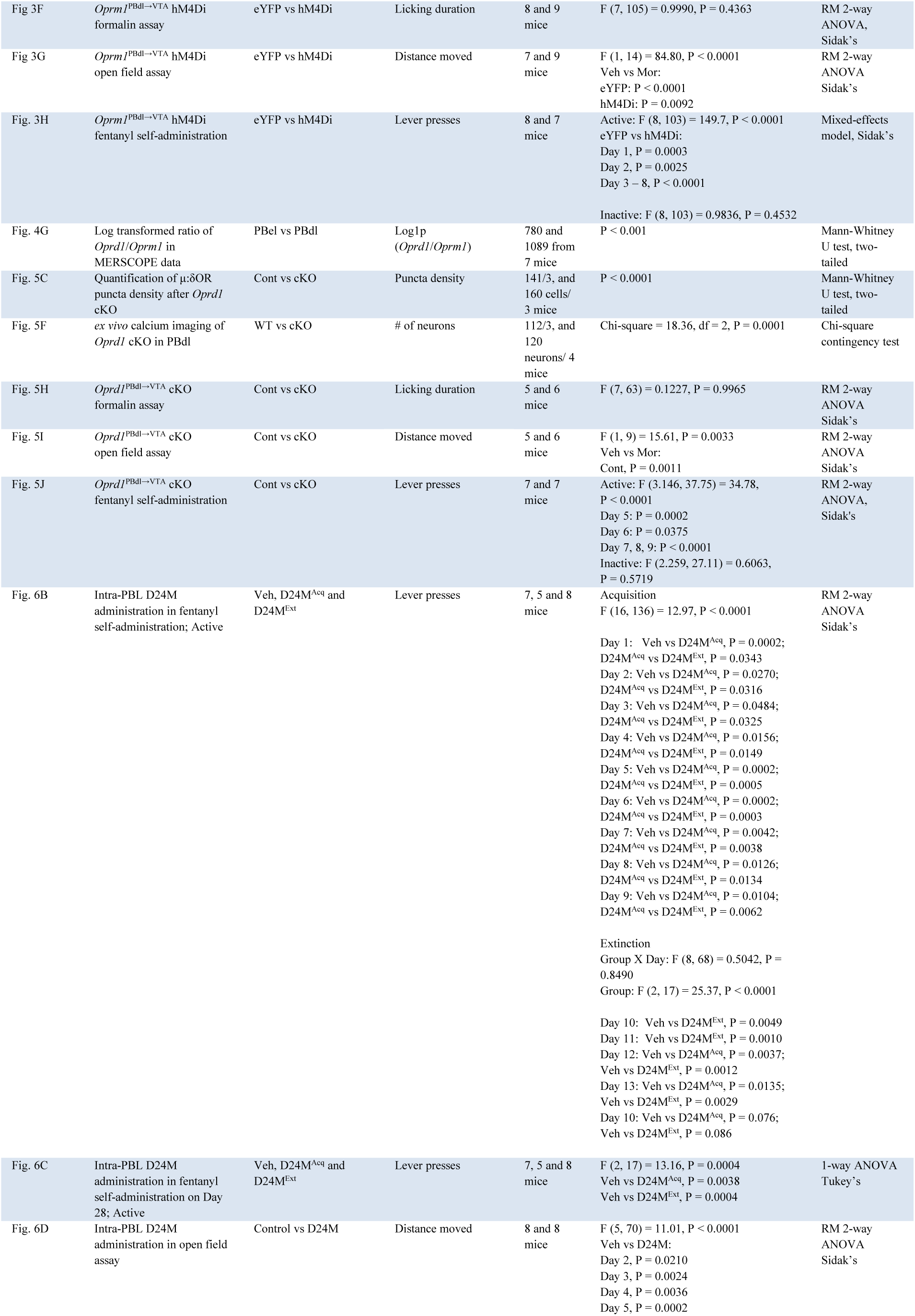
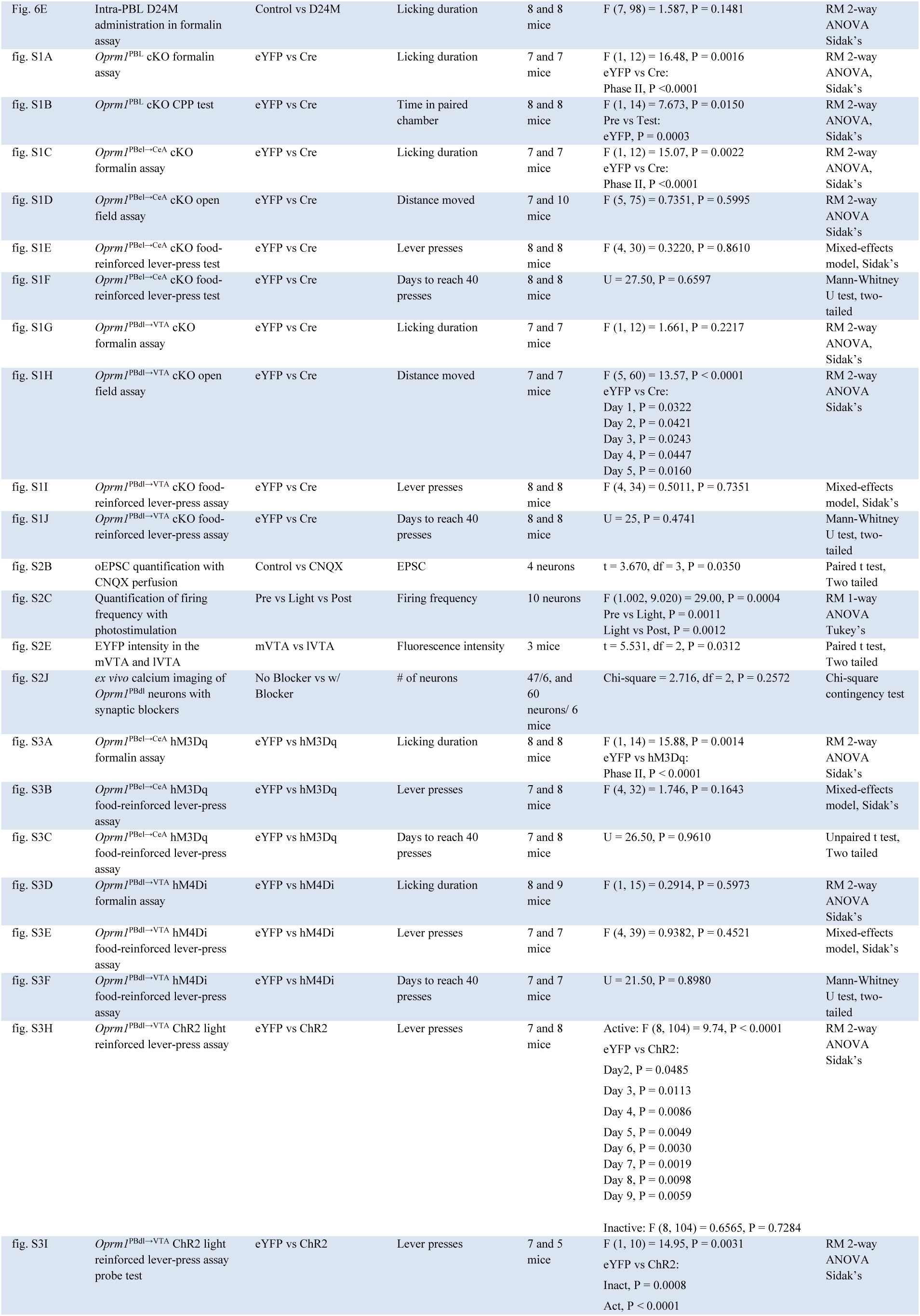
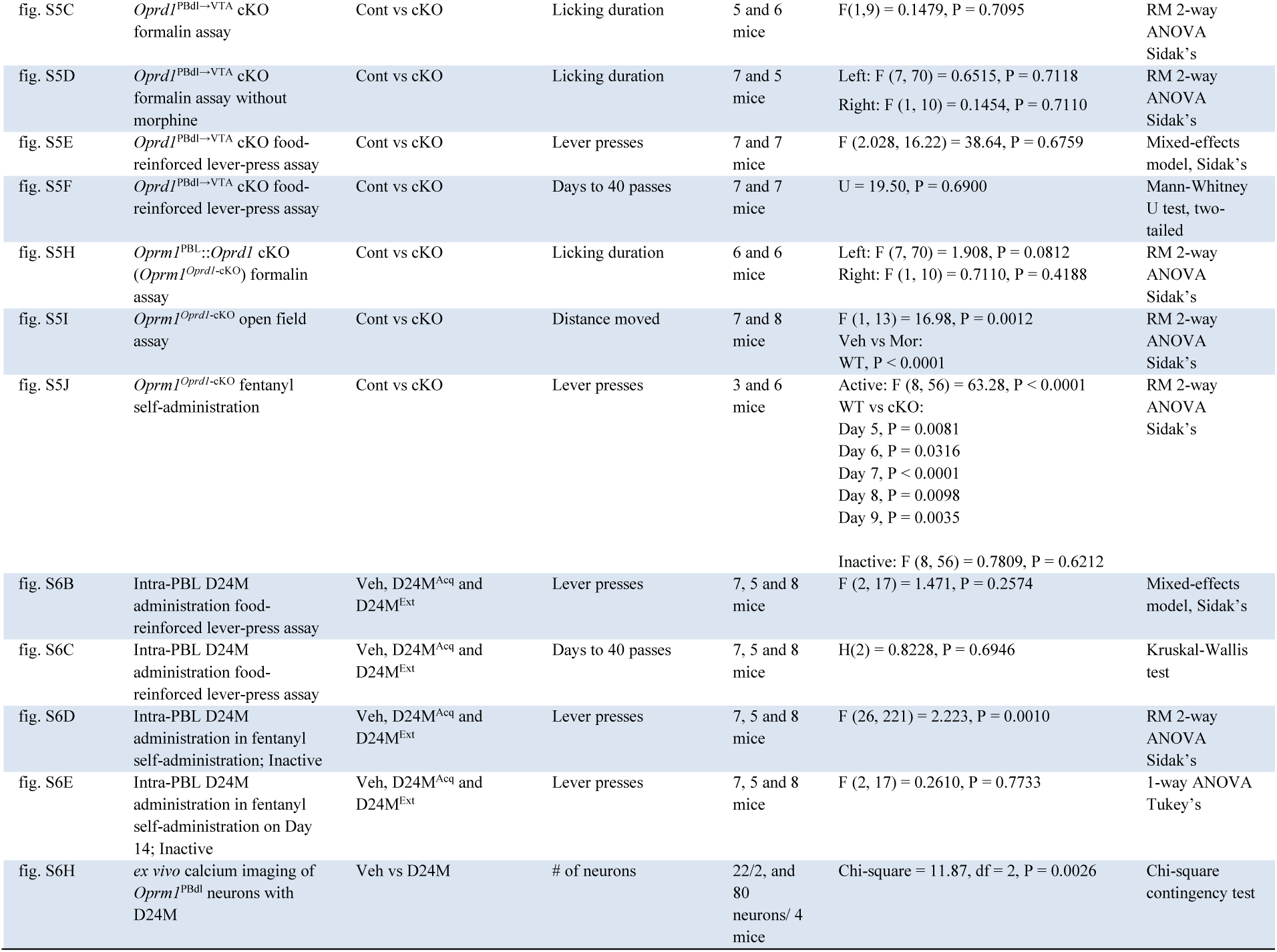
Summary of statistical analyses for the main and supplementary figures.

## Notes

### Competing Interest Statement

The authors have declared no competing interest.

## References

1. N. D. Volkow, E. B. Jones, E. B. Einstein, E. M. Wargo, Prevention and Treatment of Opioid Misuse and Addiction: A Review. JAMA Psychiatry 76, 208–216 (2019).

2. N. D. Volkow, A. T. McLellan, Opioid Abuse in Chronic Pain — Misconceptions and Mitigation Strategies. New England Journal of Medicine 374, 1253–1263 (2016).

3. R. A. North, J. T. Williams, A. Surprenant, M. J. Christie, Mu and delta receptors belong to a family of receptors that are coupled to potassium channels. Proc Natl Acad Sci U S A 84, 5487–5491 (1987).

4. R. Al-Hasani, M. R. Bruchas, Molecular mechanisms of opioid receptor-dependent signaling and behavior. Anesthesiology 115, 1363–1381 (2011).

5. H. W. D. Matthes et al., Loss of morphine-induced analgesia, reward effect and withdrawal symptoms in mice lacking the µ-opioid-receptor gene. Nature 383, 819–823 (1996).

6. H. L. Fields, E. B. Margolis, Understanding opioid reward. Trends in Neurosciences 38, 217–225 (2015).

7. Y. Chen, A. Mestek, J. Liu, J. A. Hurley, L. Yu, Molecular cloning and functional expression of a mu-opioid receptor from rat brain. Mol Pharmacol 44, 8–12 (1993).

8. J. Le Merrer, J. A. J. Becker, K. Befort, B. L. Kieffer, Reward Processing by the Opioid System in the Brain. Physiological Reviews 89, 1379–1412 (2009).

9. S. W. Johnson, R. A. North, Opioids excite dopamine neurons by hyperpolarization of local interneurons. Journal of Neuroscience 12, 483–488 (1992).

10. M. Jalabert et al., Neuronal circuits underlying acute morphine action on dopamine neurons. Proc Natl Acad Sci U S A 108, 16446–16450 (2011).

11. R. Bourdy, M. Barrot, A new control center for dopaminergic systems: pulling the VTA by the tail. Trends Neurosci 35, 681–690 (2012).

12. M. Barrot, Ineffective VTA Disinhibition in Protracted Opiate Withdrawal. Trends Neurosci 38, 672–673 (2015).

13. M. A. Bozarth, R. A. Wise, Intracranial self-administration of morphine into the ventral tegmental area in rats. Life Sciences 28, 551–555 (1981).

14. X. Y. Zhang et al., Mu-Opioid Receptors Expressed in Glutamatergic Neurons are Essential for Morphine Withdrawal. Neurosci Bull 36, 1095–1106 (2020).

15. A. C. W. Smith et al., A master regulator of opioid reward in the ventral prefrontal cortex. Science 384, eadn0886 (2024).

16. C. B. Saper, A. D. Loewy, Efferent connections of the parabrachial nucleus in the rat. Brain Res 197, 291–317 (1980).

17. M. C. Chiang et al., Divergent Neural Pathways Emanating from the Lateral Parabrachial Nucleus Mediate Distinct Components of the Pain Response. Neuron 106, 927–939.e925 (2020).

18. S. Karthik et al., Molecular ontology of the parabrachial nucleus. J Comp Neurol 530, 1658–1699 (2022).

19. R. D. Palmiter, The Parabrachial Nucleus: CGRP Neurons Function as a General Alarm. Trends Neurosci 41, 280–293 (2018).

20. J. F. Bernard, M. Alden, J. M. Besson, The organization of the efferent projections from the pontine parabrachial area to the amygdaloid complex: a Phaseolus vulgaris leucoagglutinin (PHA-L) study in the rat. J Comp Neurol 329, 201–229 (1993).

21. S. Han, M. T. Soleiman, M. E. Soden, L. S. Zweifel, R. D. Palmiter, Elucidating an Affective Pain Circuit that Creates a Threat Memory. Cell 162, 363–374 (2015).

22. S. Liu et al., Divergent brainstem opioidergic pathways that coordinate breathing with pain and emotions. Neuron 110, 857–873.e859 (2022).

23. V. Neugebauer, W. Li, G. C. Bird, J. S. Han, The amygdala and persistent pain. Neuroscientist 10, 221–234 (2004).

24. J. F. Bernard, J. M. Besson, The spino(trigemino)pontoamygdaloid pathway: electrophysiological evidence for an involvement in pain processes. J Neurophysiol 63, 473–490 (1990).

25. J. F. Bernard, H. Bester, J. M. Besson, Involvement of the spino-parabrachio -amygdaloid and -hypothalamic pathways in the autonomic and affective emotional aspects of pain. Prog Brain Res 107, 243–255 (1996).

26. D. Wang et al., Functional Divergence of Delta and Mu Opioid Receptor Organization in CNS Pain Circuits. Neuron 98, 90–108.e105 (2018).

27. E. Erbs et al., A mu–delta opioid receptor brain atlas reveals neuronal co-occurrence in subcortical networks. Brain Structure and Function 220, 677–702 (2015).

28. D. Massotte, In vivo opioid receptor heteromerization: Where do we stand? British Journal of Pharmacology 172, 420–434 (2015).

29. I. Gomes et al., Heterodimerization of μ and δ Opioid Receptors: A Role in Opiate Synergy. Journal of Neuroscience 20, RC110-RC110 (2000).

30. S. R. George et al., Oligomerization of μ-and δ-Opioid Receptors: GENERATION OF NOVEL FUNCTIONAL PROPERTIES. Journal of Biological Chemistry 275, 26128–26135 (2000).

31. A. C. Charles et al., Coexpression of δ-Opioid Receptors with μ Receptors in GH3 Cells Changes the Functional Response to μ Agonists from Inhibitory to Excitatory. Molecular Pharmacology 63, 89–95 (2003).

32. A. Gupta et al., Increased abundance of opioid receptor heteromers after chronic morphine administration. Sci Signal 3, ra54 (2010).

33. K. M. Olson et al., Synthesis and Evaluation of a Novel Bivalent Selective Antagonist for the Mu-Delta Opioid Receptor Heterodimer that Reduces Morphine Withdrawal in Mice. Journal of Medicinal Chemistry 61, 6075–6086 (2018).

34. M. M. Morgan, D. L. Peecher, J. M. Streicher, Use of home cage wheel running to assess the behavioural effects of administering a mu/delta opioid receptor heterodimer antagonist for spontaneous morphine withdrawal in the rat. Behav Brain Res 397, 112953 (2021).

35. E. B. Margolis, G. O. Hjelmstad, W. Fujita, H. L. Fields, Direct bidirectional mu-opioid control of midbrain dopamine neurons. J Neurosci 34, 14707–14716 (2014).

36. V. Coizet, E. J. Dommett, E. M. Klop, P. Redgrave, P. G. Overton, The parabrachial nucleus is a critical link in the transmission of short latency nociceptive information to midbrain dopaminergic neurons. Neuroscience 168, 263–272 (2010).

37. H. Yang et al., Pain modulates dopamine neurons via a spinal–parabrachial–mesencephalic circuit. Nature Neuroscience 24, 1402–1413 (2021).

38. L. Zhang et al., Activation of parabrachial nucleus -ventral tegmental area pathway underlies the comorbid depression in chronic neuropathic pain in mice. Cell Reports 37, 109936–109936 (2021).

39. T. Nagashima et al., State-dependent modulation of positive and negative affective valences by a parabrachial nucleus-to-ventral tegmental area pathway in mice. Front Neural Circuits 17, 1273322 (2023).

40. B. Peng et al., A pontomesencephalic-mesolimbic circuit modulates activity-based anorexia. Sci Adv 12, eaee1476 (2026).

41. R. I. Osnaya-Ramirez et al., Ventral Tegmental Area Dopamine Neurons Regulated by the Parabrachial Nucleus Mediate Long-Term Aversive Memory. Biol Psychiatry, (2025).

42. W. Han et al., A Neural Circuit for Gut-Induced Reward. Cell 175, 665–678.e623 (2018).

43. J. D. Boughter, L. Lu, L. N. Saites, K. Tokita, Sweet and bitter taste stimuli activate VTA projection neurons in the parabrachial nucleus. Brain Research 1714, 99–110 (2019).

44. X.-Y. Su et al., A touch-guided neural circuit regulates motivated gnawing to maintain dental alignment. Neuron 114, 2020–2033. e2028 (2026).

45. R. Rozenfeld, L. A. Devi, Receptor heterodimerization leads to a switch in signaling: beta-arrestin2-mediated ERK activation by mu-delta opioid receptor heterodimers. FASEB J 21, 2455–2465 (2007).

46. P. Zhou et al., Single-molecule methods for characterizing receptor dimers reveal metastable opioid receptor homodimers that induce functional modulation. Nat Commun 16, 9858 (2025).

47. P. Zhou et al., Single-molecule characterization of opioid receptor heterodimers reveals soluble micro-delta dimer blocker peptide alleviates morphine tolerance. Nat Commun 16, 9859 (2025).

## References

47. S. Nardone et al., A spatially-resolved transcriptional atlas of the murine dorsal pons at single-cell resolution. Nature communications 15, 1966 (2024).

48. J. L. Pauli et al., Molecular and anatomical characterization of parabrachial neurons and their axonal projections. Elife 11, e81868 (2022).

49. F. A. Wolf, P. Angerer, F. J. Theis, SCANPY: large-scale single-cell gene expression data analysis. Genome biology 19, 15 (2018).

50. W. Sun et al., Spatial transcriptomics reveal neuron–astrocyte synergy in long-term memory. Nature 627, 374–381 (2024).

51. I. Korsunsky et al., Fast, sensitive and accurate integration of single-cell data with Harmony. Nature methods 16, 1289–1296 (2019).

52. V. A. Traag, L. Waltman, N. J. Van Eck, From Louvain to Leiden: guaranteeing well-connected communities. Scientific reports 9, 5233 (2019).

53. A. D. Edelstein et al., Advanced methods of microscope control using μManager software. Journal of biological methods 1, e10 (2014).

54. J. Schindelin et al., Fiji: an open-source platform for biological-image analysis. Nature methods 9, 676–682 (2012).

55. G. H. Pyeon, J.-H. Kim, J.-S. Choi, Y. S. Jo, Activation of CGRP neurons in the parabrachial nucleus suppresses addictive behavior. Proceedings of the National Academy of Sciences 121, e2401929121 (2024).

