## Supplementary Information for "Opposing opioid actions in parallel brainstem circuits dissociate analgesia and reinforcement"

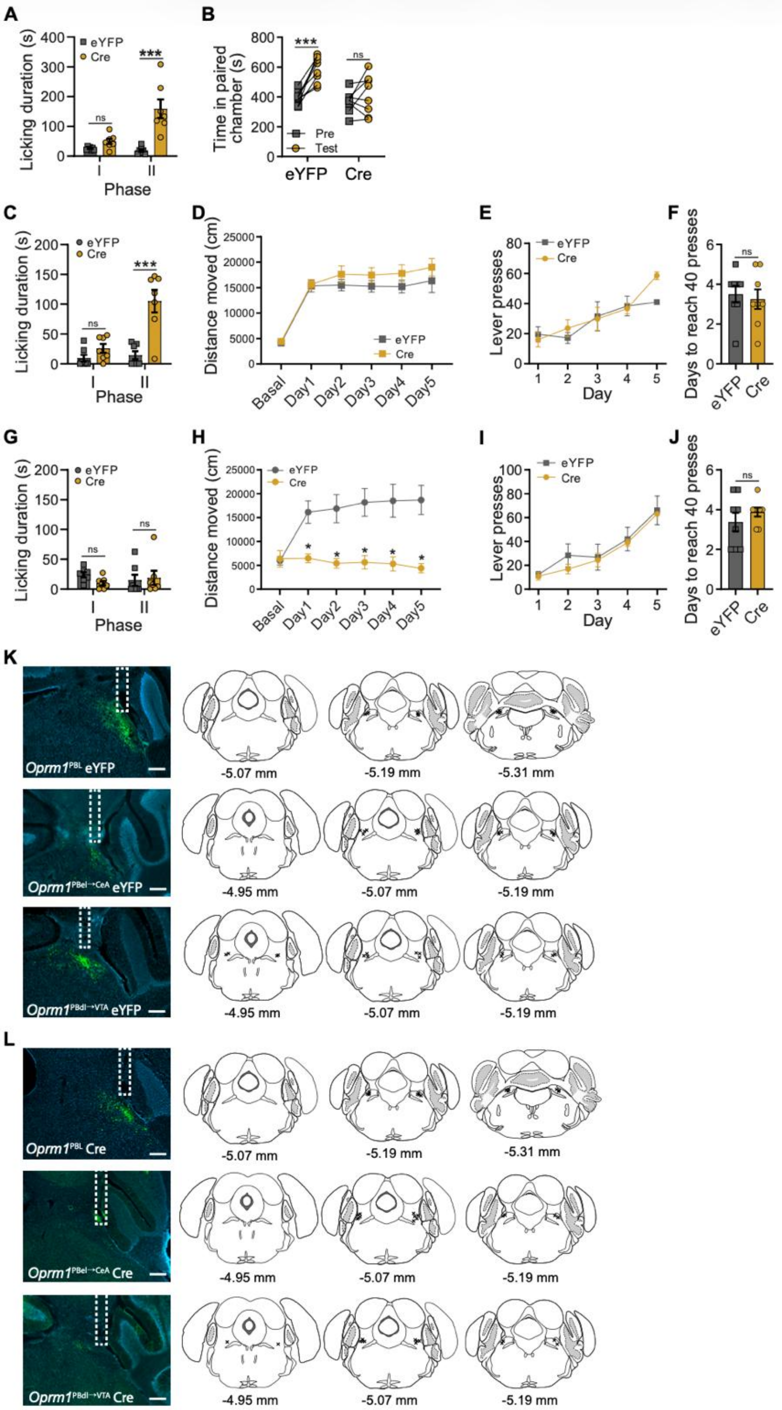


**Fig. S1. Behavioral characterization of projection-specific *Oprm1* knockout mice.**
**(A)** Nocifensive licking duration during phases I and II of the formalin assay following whole-PBL deletion of *Oprm1* (related to Fig. 1B). **(B)** Time spent in the morphine-paired chamber before (Pre) and after (Test) conditioned place preference following 5 days of conditioning with morphine (20mg/kg, i.p.; n = 8 mice per group). **(C)** Nocifensive licking duration during phases I and II of the formalin assay following *Oprm1* deletion in PBel→CeA neurons (related to Fig. 1I). **(D-F)** Behavioral characterization of PBel→CeA *Oprm1* conditional knockout (Cre) and eYFP control mice (related to Fig. 1, H to K): total distance moved during a 5-day morphine challenge (D); lever presses during food-reinforced operant training (E); and days required to reach the training criterion (F; 40 lever presses). **(G)** Nocifensive licking duration during phases

I and II of the formalin assay following *Oprm1* deletion in PBdl→VTA neurons (related to Fig. 1M). **(H-J)** Behavioral characterization of PBdl→VTA *Oprm1* conditional knockout (Cre) and eYFP control mice (related to Fig. 1, L to O): total distance moved during a 5-day morphine challenge (H); lever presses during food-reinforced operant training (I); and days required to reach the training criterion (J; 40 lever presses). **(K and L)** Representative images of viral expression with cannula placements (dashed outlines) and atlas schematics showing cannula tip locations across mice in eYFP control (K) and Cre-expressing conditional knockout (L) mice for whole-PBL, PBel→CeA, and PBdl→VTA population targeting. Scale bars, 500 μm. Data are mean ± SEM. Two-way repeated measures ANOVA (A–D, G–I), mixed-effects model (E, I) with Šídák’s post hoc test, and two-tailed Mann-Whitney *U* tests (F, J) were used for statistical analysis. Sample sizes and details of statistical analyses are provided in table S1.

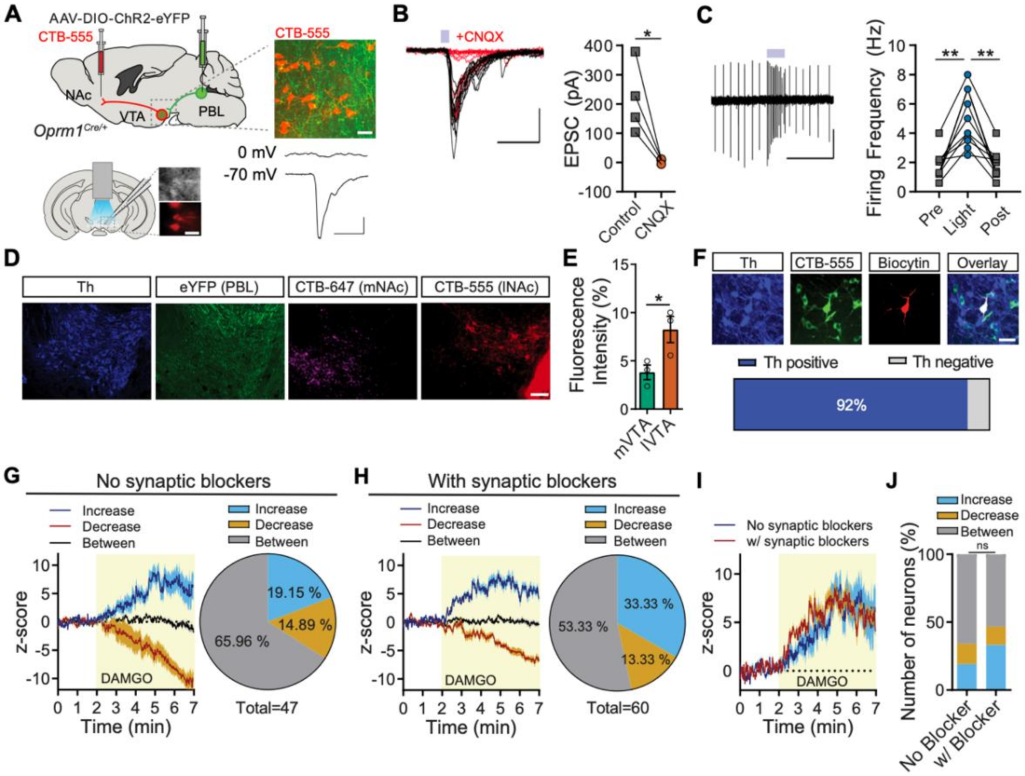


**Fig. S2. Synaptic connectivity between $Oprm1^{PBL}$ terminals and VTA DA neurons.**

**(A)** Schematic showing Cre-dependent expression of ChR2 in $Oprm1^{PBdl \rightarrow VTA}$ terminals and retrograde labeling of nucleus accumbens (NAc)-projecting VTA neurons with CTB-555. A representative image of labeled terminals and neurons. Below, schematic of whole-cell recordings from NAc-projecting VTA neurons with photostimulation of $Oprm1^{PBL \rightarrow VTA}$ terminals and example traces of light-evoked synaptic currents recorded at −70 mV and 0 mV. Scale bars, 20 μm (top) and 10 ms, 50 pA (bottom). **(B)** Example traces and quantification of optically evoked excitatory postsynaptic currents (oEPSCs) before (black traces) and after perfusion (red traces) with CNQX (10 μM) ($n = 4$ neurons) during 30 consecutive stimulations. oEPSCs were recorded in the presence of picrotoxin (100 μM). Scale bar, 10 ms, 50 pA. **(C)** Example cell-attached recordings and quantification of firing frequency before, during, and after photostimulation of $Oprm1^{PBL \rightarrow VTA}$ terminals in VTA neurons ($n = 10$ neurons). **(D)** Representative images showing $Oprm1^{PBL \rightarrow VTA}$ terminals in medial and lateral VTA labeled with retrograde tracers injected into medial NAc (mNAc; CTB-555) and lateral NAc (lNAc; CTB-647). Blue, TH; green, eYFP. **(E)** Quantification of eYFP fluorescence intensity in medial VTA (mVTA) and lateral VTA (lVTA) ($n = 3$ mice). **(F)** Representative images of TH immunostaining in biocytin-filled patched neurons and quantification of the proportion of TH-positive cells among recorded neurons. **(G-J)** DAMGO-induced calcium responses in PBdl→VTA neurons projection-specifically labeled with GCaMP6s from wildtype (WT) mice: average calcium traces and pie chart showing responses during DAMGO (1 μM) application without synaptic blockers (G; 47 neurons from 6 mice); average calcium traces and pie chart showing responses during DAMGO (1 μM) application in the presence of synaptic blockers (TTX 500 nM, bicuculline 10 μM, CNQX 10 μM, DL-AP5 50 μM) (H; 60 neurons from 6 mice); average calcium traces and pie chart showing increased activity during DAMGO application in recordings performed with and without synaptic blockers (I); and quantification of the proportions of neurons with increased, decreased, or unchanged activity during DAMGO application under the two recording conditions (J). Data are mean ± SEM. Two-tailed paired t tests (B, E), one-way repeated-measures ANOVA with Tukey’s post hoc test (C), and a chi-square contingency test (J) were used for statistical analysis. Details of statistical analyses are provided in table S1.

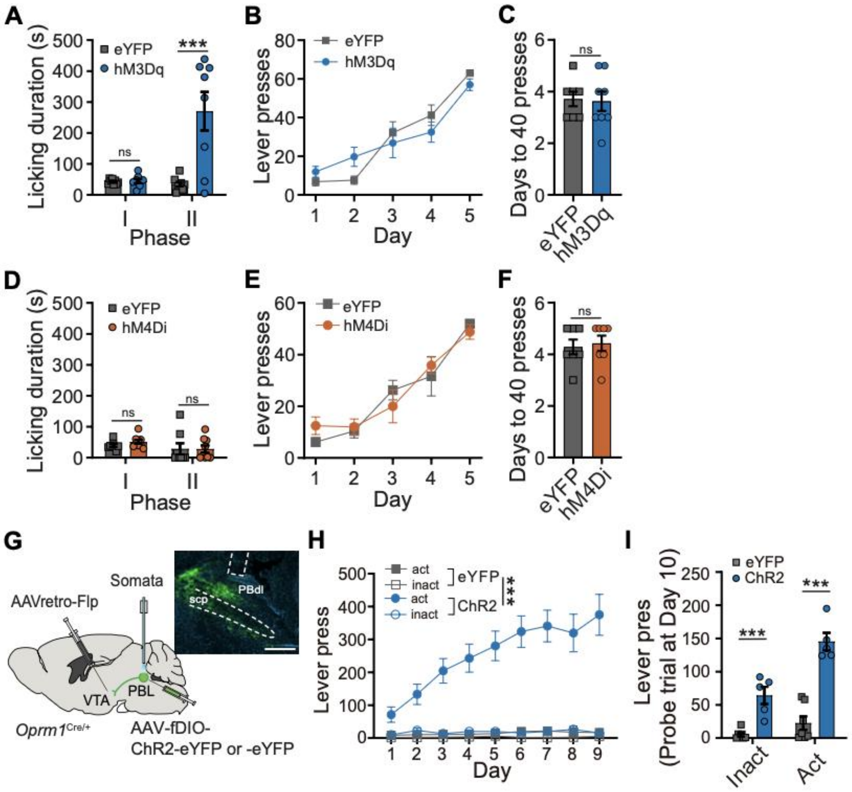


**Fig. S3. Chemogenetic and optogenetic modulation of parabrachial projection neurons.**
**(A-C)** Behavioral characterization following chemogenetic activation of *Oprm1*$^{PBel \rightarrow CeA}$ neurons (related to Fig. 3, A to D): nocifensive licking duration during phases I and II of the formalin assay (A); lever presses across food-reinforced operant training days (B); and days required to reach the training criterion (C; 40 lever presses). **(D-F)** Behavioral characterization following chemogenetic inhibition of *Oprm1*$^{PBdl \rightarrow VTA}$ neurons (related to Fig. 3, E to H): nocifensive licking duration during phases I and II of the formalin assay (D); lever presses across food-reinforced operant training days (E); and days required to reach the training criterion (F; 40 lever presses). **(G)** Schematic of optogenetic activation of the PBL→VTA pathway with a representative image showing ChR2-eYFP expression in the PBdl. Scale bar, 500 μm. **(H)** Optogenetic intracranial self-stimulation showing active and inactive lever presses across training days. Each active lever press triggered 3 s of photostimulation (10 Hz), followed by a 5-s timeout. Inactive lever presses had no programmed consequences. **(I)** Active and inactive lever presses during a probe test performed without photostimulation after training. Data are mean ± SEM. Two-way repeated measures ANOVA (A, D, H, I) and mixed-effects model (B, E) with Šídák’s post hoc test, and two-tailed Mann-Whitney *U* tests (C, F) were used for statistical analysis. Details of statistical analyses are provided in table S1.

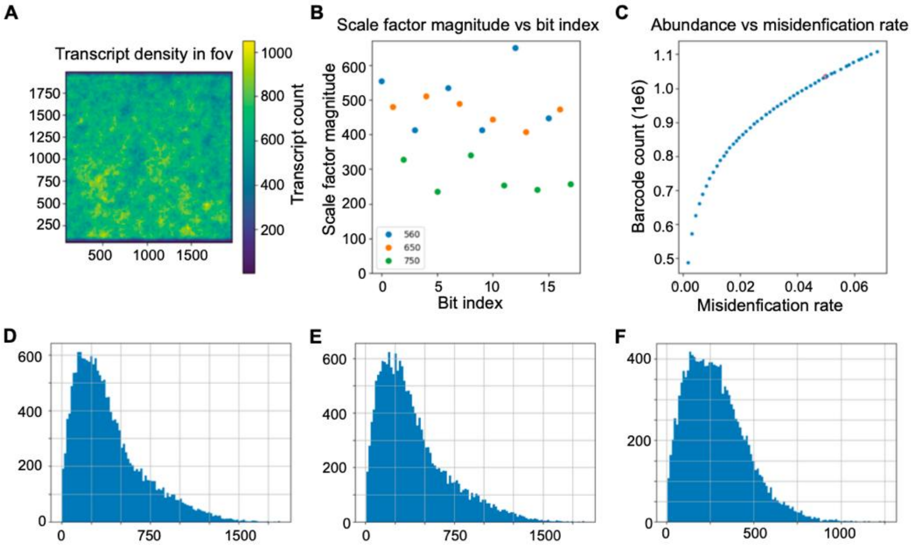


**Fig. S4. Quality control metrics for MERFISH spatial transcriptomics.**
**(A)** Spatial transcript density map within a representative field of view (FOV). Color scale indicates transcript counts per spatial bin. **(B)** Scale factor magnitude plotted against bit index for the three optical readout channels (560 nm, blue; 650 nm, orange; 750 nm, green). **(C)** Total decoded barcode abundance plotted as a function of the estimated misidentification rate. **(D–F)** Frequency histograms showing transcript density distributions during sequential quality control filtering of segmented cells. Cells were filtered based on spatial volume (30–2000 $\mu m^3$) (D), minimum transcript count (>10 transcripts per cell) (E), and exclusion of cells with high blank-gene signal (<10 blank transcripts per cell) (F).

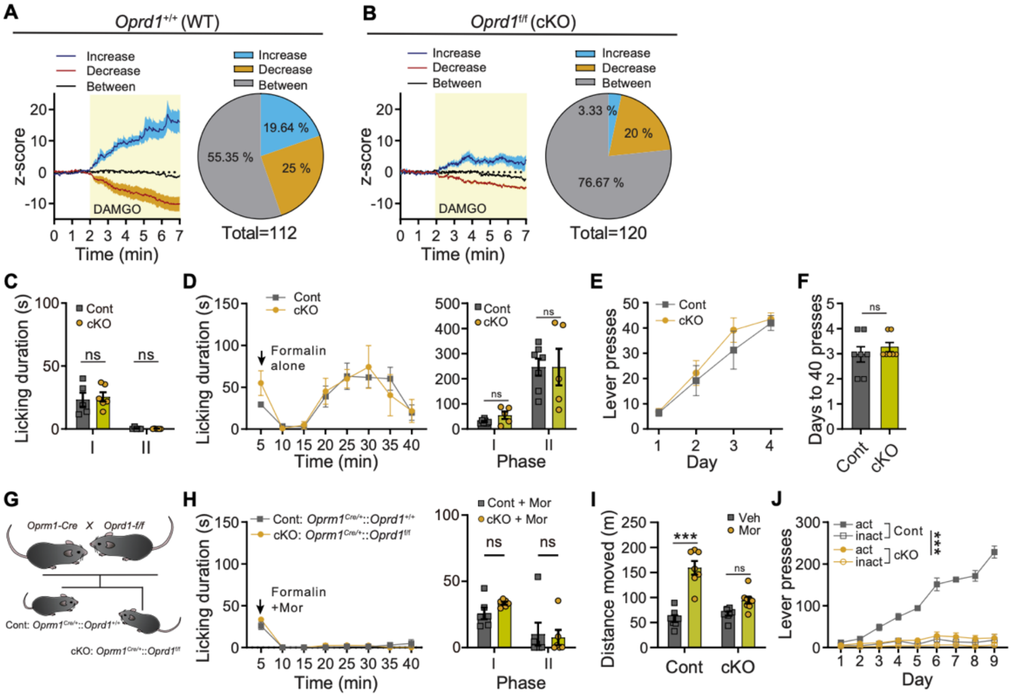


**Fig. S5. DAMGO responses in PBdl→VTA neurons and behavioral characterization of $Oprm1^{Cre/+}::Oprd1^{f/f}$ conditional knockout mice.**

**(A and B)** Comparison of DAMGO-induced calcium responses between WT and projection-specific *Oprd1* conditional knockout (cKO) PBdl→VTA neurons (related to Fig 5, D to G): average calcium traces and pie chart showing responses to DAMGO (1 μM) in WT mice (A; n = 3 mice); and corresponding response in cKO mice (B; n = 4 mice). Neurons were classified as increased (z-score > 2), decreased (z-score < −2), or unchanged. **(C–F)** Behavioral characterization of control mice and mice with conditional deletion of *Oprd1* in PBdl→VTA neurons (related to Fig. 5, H to J): nocifensive licking duration during phases I and II of the formalin assay after morphine administration (C); in the absence of morphine (D); lever presses across food-reinforced operant training days (E); and days required to reach the training criterion (F; 40 lever presses). (**G-J**) Genetic strategy and behavioral characterization following conditional deletion of *Oprd1* in *Oprm1*-expressing neurons: crossing $Oprd1^{f/f}$ mice with $Oprm1^{cre}$ mice (G); formalin assay with morphine administration (H; both groups: n = 6 mice); open field locomotion following saline or morphine injection (I; Cont, n = 7; cKO, n = 8 mice); fentanyl self-administration showing active and inactive lever presses across training days (J; Cont, n = 3; cKO, n = 6 mice). Data are mean ± SEM. Two-way repeated-measures ANOVA (C, D, H to J), mixed-effects model with Šídák’s post hoc test (E), and two-tailed Mann–Whitney *U* test (F) were used for statistical analysis. Details of statistical analyses are provided in table S1. Details of statistical analyses are provided in table S1.

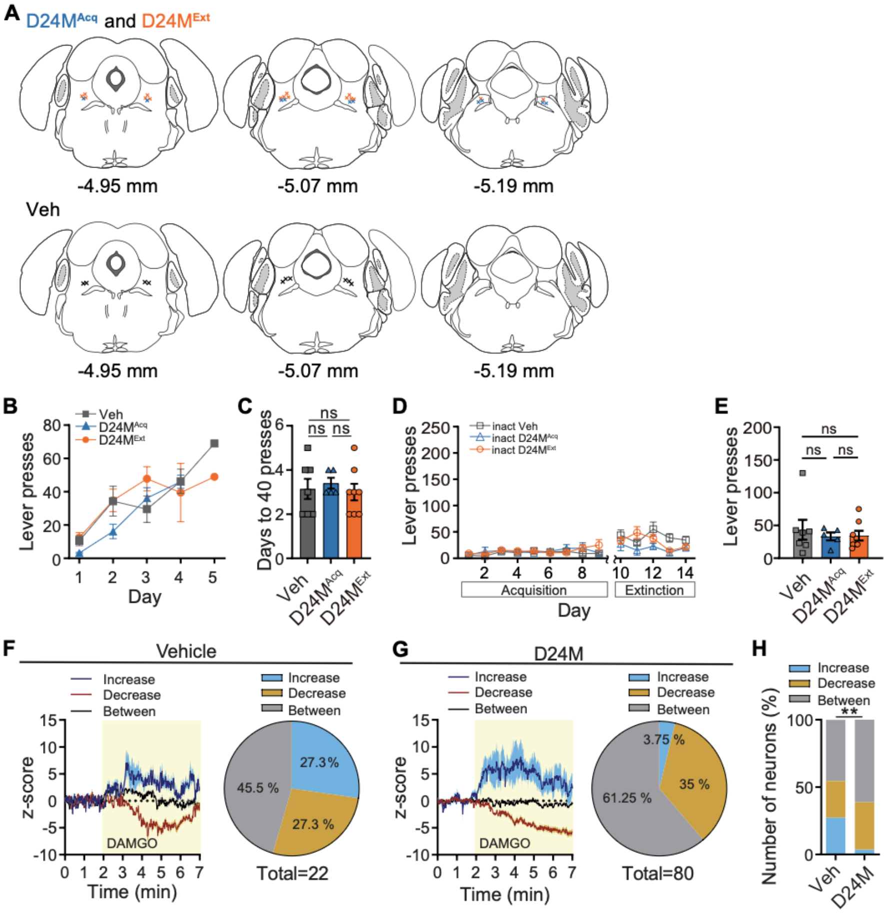


**Fig. S6. Effects of MOR–DOR antagonist on PBdl→VTA neuron responses.**

**(A)** Representative cannula placements in the parabrachial nucleus (PBL) for mice receiving D24M or vehicle infusion (related to Fig. 6). **(B)** Food-reinforced operant training showing lever presses across training days in mice receiving vehicle or D24M infusion. **(C)** Days required to reach the training criterion (40 lever presses) in mice receiving vehicle or D24M infusion. **(D)** Inactive lever presses during fentanyl self-administration and subsequent extinction sessions (related to Fig. 6B). **(E)** Inactive lever presses during a probe test conducted 2 weeks after the final extinction session (related to Fig. 6C). **(F)** Average calcium traces and pie chart showing responses of PBdl→VTA neurons during DAMGO (1 μM) application in vehicle-treated slices ($n = 2$ mice). Neurons were classified as increased (z-score $> 2$), decreased (z-score $< -2$), or unchanged. **(G)** Average calcium traces and pie chart showing responses of PBdl→VTA neurons during DAMGO (1 μM) application in slices treated with D24M (1 μM) ($n = 4$ mice). **(H)** Quantification of the proportions of neurons showing increased, decreased, or unchanged activity during DAMGO application in vehicle and D24M conditions. Data are mean ± SEM. Mixed-effects model with Šídák’s post hoc test (B), Kruskal-Wallis test (C), two-way repeated measures ANOVA (D), one-way ANOVA with Tukey’s post hoc test (E), and chi-square contingency test (H) were used for statistical analysis. Details of statistical analyses are provided in table S1.

### Table S1. Summary of statistical analyses for the main and supplementary figures.

| Figure | Experiment | Cohort | Compared effects | N | P | test |
|---|---|---|---|---|---|---|
| Fig. 1B | $Oprm1^{\mathrm{PBL}}$ cKO formalin assay | eYFP vs Cre | Licking duration | 7 and 7 mice | $F (7, 84) = 5.788$, $P < 0.0001$<br>eYFP vs Cre:<br>30 min, $P = 0.0344$. | RM 2-way ANOVA, Sidak’s |
| Fig. 1C | $Oprm1^{\mathrm{PBL}}$ cKO open field assay | eYFP vs Cre | Distance moved | 8 and 8 mice | $F (1, 14) = 22.51$, $P =0.0003$<br>Veh vs Mor:<br>WT, $P < 0.0001$. | RM 2-way ANOVA, Sidak’s |
| Fig 1D | $Oprm1^{\mathrm{PBL}}$ cKO fentanyl self-administration | eYFP vs Cre | Lever presses | 7 and 7 mice | Active: $F (8, 96) = 22.46$, $P < 0.0001$<br>eYFP vs Cre:<br>Day 3, $P = 0.0213$<br>Day 5, $P = 0.0378$<br>Day 6, $P = 0.0022$<br>Day 7, $P = 0.0085$<br>Day 8, $P = 0.0078$<br>Day 9, $P = 0.0268$<br><br>Inactive: $F (8, 96) = 0.8557$, $P = 0.5566$ | RM 2-way ANOVA, Sidak’s |
| Fig 1G | Projection specific retrograde labeling of PBL Oprm1 neurons | mCherry vs eYFP | Number of labeled neurons | 18 slices/ 3 mice | $F (2, 51) = 176.8$, $P < 0.0001$<br>PBel:<br>mCherry vs eYFP, $P < 0.0001$<br>mCherry vs Overlap, $P < 0.0001$<br><br>PBdl:<br>mCherry vs eYFP, $P < 0.0001$<br>eYFP vs Overlap, $P < 0.0001$ | RM 2-way ANOVA, Sidak’s |
| Fig 1I | $Oprm1^{\mathrm{PBel \rightarrow CeA}}$ cKO formalin assay | eYFP vs Cre | Licking duration | 7 and 7 mice | $F (7, 84) = 2.420$, $P = 0.0262$ | RM 2-way ANOVA, Sidak’s |
| Fig 1J | $Oprm1^{\mathrm{PBel \rightarrow CeA}}$ cKO open field assay | eYFP vs Cre | Distance moved | 7 and 10 mice | $F (1, 15) = 2.144\text{e-}005$, $P = 0.9964$<br>Veh vs Mor:<br>eYFP, $P <0.0001$<br>Cre, $P < 0.0001$ | RM 2-way ANOVA, Sidak’s |
| Fig 1K | $Oprm1^{\mathrm{PBel \rightarrow CeA}}$ cKO fentanyl self-administration | eYFP vs Cre | Lever presses | 8 and 8 mice | Active: $F (8, 112) = 1.054$, $P = 0.4005$<br>Inactive: $F (8, 112) = 0.6438$, $P = 0.7394$ | RM 2-way ANOVA, Sidak’s |
| Fig 1M | $Oprm1^{\mathrm{PBdl \rightarrow VTA}}$ cKO formalin assay | eYFP vs Cre | Licking duration | 7 and 7 mice | Left: $F (7, 84) = 3.487$, $P = 0.0025$ | RM 2-way ANOVA, Sidak’s |
| Fig 1N | $Oprm1^{\mathrm{PBdl \rightarrow VTA}}$ cKO open field assay | eYFP vs Cre | Distance moved | 7 and 5 mice | $F (1, 12) = 10.75$, $P = 0.002$<br>Veh vs Mor:<br>eYFP, $P = 0.0002$ | RM 2-way ANOVA, Sidak’s |
| Fig 1O | $Oprm1^{\mathrm{PBdl \rightarrow VTA}}$ cKO fentanyl self-administration | eYFP vs Cre | Lever presses | 7 and 5 mice | Active: $F (8, 112) = 168.4$, $P < 0.0001$<br>eYFP vs Cre:<br>Day 2, $P = 0.0017$<br>Day 3, $P = 0.0018$<br>Day 4-9, $P < 0.0001$<br><br>Inactive: $F (8, 112) = 0.9225$, $P = 0.5009$ | RM 2-way ANOVA, Sidak’s |
| Fig 2F | $Oprm1^{\mathrm{PBel \rightarrow CeA}}$ neuron fiberphotometry during morphine injection | $Oprm1^{\mathrm{PBel \rightarrow CeA}}$::GCaMP6s, Veh vs Mor | AUC | 6 mice | $t = 4.998$, $df = 5$, $P = 0.0041$ | Paired t test, Two tailed |
| Fig 2H | $Oprm1^{\mathrm{PBdl \rightarrow VTA}}$ neuron fiberphotometry during morphine injection | $Oprm1^{\mathrm{PBdl \rightarrow VTA}}$::GCaMP6s, Veh vs Mor | AUC | 7 mice | $t = 3.531$, $df = 6$, $P = 0.0124$ | Paired t test, Two tailed |
| Fig 2J | NAc dopamine monitoring during $Oprm1^{\mathrm{PBdl \rightarrow VTA}}$ terminal stimulation and morphine | $Oprm1^{\mathrm{PBdl \rightarrow VTA}}$::ChR2 NAc $\mathrm{GRAB_{DA}}$, Veh vs Mor | AUC | 4 mice, 5trials/ mouse | $F (1, 38) = 0.2654$, $P = 0.6094$<br>Veh vs Mor:<br>5–10, $P = 0.0005$<br>10–20, $P < 0.0001$ | RM 2-way ANOVA, Sidak’s |
| Fig 2L | NAc dopamine monitoring during $Oprm1^{\mathrm{PBdl \rightarrow VTA}}$ chemogenetic inhibition in the presence morphine | $Oprm1^{\mathrm{PBdl \rightarrow VTA}}$::hM4Di NAc $\mathrm{GRAB_{DA}}$, Saline vs CNO | AUC | 6 mice | $t = 2.593$, $df = 5$, $P = 0.0486$ | Paired t test, Two tailed |
| Fig 3B | $Oprm1^{\mathrm{PBel \rightarrow CeA}}$ hM3Dq formalin assay | eYFP vs hM3Dq | Licking duration | 8 and 8 mice | $F (7, 98) = 6.172$, $P < 0.0001$<br>eYFP vs hM3Dq:<br>30 min, $P = 0.0476$ | RM 2-way ANOVA, Sidak’s |
| Fig 3C | $Oprm1^{\mathrm{PBel \rightarrow CeA}}$ hM3Dq open field assay | eYFP vs hM3Dq | Distance moved | 8 and 8 mice | $F (1, 14) = 0.6934$, $P=0.4190$<br>Veh vs Mor:<br>eYFP: $P < 0.0001$<br>hM3Dq: $P < 0.0001$ | RM 2-way ANOVA, Sidak’s |
| Fig 3D | $Oprm1^{\mathrm{PBel \rightarrow CeA}}$ hM3Dq fentanyl self-administration | eYFP vs hM3Dq | Lever presses | 7 and 8 mice | Active: $F (8, 104) = 8.159$, $P < 0.0001$<br>eYFP vs hM3Dq:<br>Day 3, $P = 0.0199$<br>Day 7, $P = 0.0467$<br>Day 8, $P = 0.0400$ | RM 2-way ANOVA, Sidak’s |

| | | | | | | |
|---|---|---|---|---|---|---|
| | | | | | Inactive: $F (8, 104) = 2.084$, $P = 0.0439$ | |
| Fig 3F | *Oprm1*$^{PBdl→VTA}$ hM4Di formalin assay | eYFP vs hM4Di | Licking duration | 8 and 9 mice | $F (7, 105) = 0.9990$, $P = 0.4363$ | RM 2-way ANOVA, Sidak’s |
| Fig 3G | *Oprm1*$^{PBdl→VTA}$ hM4Di open field assay | eYFP vs hM4Di | Distance moved | 7 and 9 mice | $F (1, 14) = 84.80$, $P < 0.0001$<br>Veh vs Mor:<br>eYFP: $P < 0.0001$<br>hM4Di: $P = 0.0092$ | RM 2-way ANOVA Sidak’s |
| Fig. 3H | *Oprm1*$^{PBdl→VTA}$ hM4Di fentanyl self-administration | eYFP vs hM4Di | Lever presses | 8 and 7 mice | Active: $F (8, 103) = 149.7$, $P < 0.0001$<br>eYFP vs hM4Di:<br>Day 1, $P = 0.0003$<br>Day 2, $P = 0.0025$<br>Day 3 – 8, $P < 0.0001$<br><br>Inactive: $F (8, 103) = 0.9836$, $P = 0.4532$ | Mixed-effects model, Sidak’s |
| Fig. 4G | Log transformed ratio of *Oprd1*/*Oprm1* in MERSCOPE data | PBel vs PBdl | Log1p (*Oprd1*/*Oprm1*) | 780 and 1089 from 7 mice | $P < 0.001$ | Mann-Whitney U test, two-tailed |
| Fig. 5C | Quantification of μ:δOR puncta density after *Oprd1* cKO | Cont vs cKO | Puncta density | 141/3, and 160 cells/ 3 mice | $P < 0.0001$ | Mann-Whitney U test, two-tailed |
| Fig. 5F | *ex vivo* calcium imaging of *Oprd1* cKO in PBdl | WT vs cKO | # of neurons | 112/3, and 120 neurons/ 4 mice | Chi-square = 18.36, df = 2, $P = 0.0001$ | Chi-square contingency test |
| Fig. 5H | *Oprd1*$^{PBdl→VTA}$ cKO formalin assay | Cont vs cKO | Licking duration | 5 and 6 mice | $F (7, 63) = 0.1227$, $P = 0.9965$ | RM 2-way ANOVA Sidak’s |
| Fig. 5I | *Oprd1*$^{PBdl→VTA}$ cKO open field assay | Cont vs cKO | Distance moved | 5 and 6 mice | $F (1, 9) = 15.61$, $P = 0.0033$<br>Veh vs Mor:<br>Cont, $P = 0.0011$ | RM 2-way ANOVA Sidak’s |
| Fig. 5J | *Oprd1*$^{PBdl→VTA}$ cKO fentanyl self-administration | Cont vs cKO | Lever presses | 7 and 7 mice | Active: $F (3.146, 37.75) = 34.78$, $P < 0.0001$<br>Day 5: $P = 0.0002$<br>Day 6: $P = 0.0375$<br>Day 7, 8, 9: $P < 0.0001$<br>Inactive: $F (2.259, 27.11) = 0.6063$, $P = 0.5719$ | RM 2-way ANOVA, Sidak's |
| Fig. 6B | Intra-PBL D24M administration in fentanyl self-administration; Active | Veh, $D24M^{Acq}$ and $D24M^{Ext}$ | Lever presses | 7, 5 and 8 mice | Acquisition<br>$F (16, 136) = 12.97$, $P < 0.0001$<br><br>Day 1: Veh vs $D24M^{Acq}$, $P = 0.0002$; $D24M^{Acq}$ vs $D24M^{Ext}$, $P = 0.0343$<br>Day 2: Veh vs $D24M^{Acq}$, $P = 0.0270$; $D24M^{Acq}$ vs $D24M^{Ext}$, $P = 0.0316$<br>Day 3: Veh vs $D24M^{Acq}$, $P = 0.0484$; $D24M^{Acq}$ vs $D24M^{Ext}$, $P = 0.0325$<br>Day 4: Veh vs $D24M^{Acq}$, $P = 0.0156$; $D24M^{Acq}$ vs $D24M^{Ext}$, $P = 0.0149$<br>Day 5: Veh vs $D24M^{Acq}$, $P = 0.0002$; $D24M^{Acq}$ vs $D24M^{Ext}$, $P = 0.0005$<br>Day 6: Veh vs $D24M^{Acq}$, $P = 0.0002$; $D24M^{Acq}$ vs $D24M^{Ext}$, $P = 0.0003$<br>Day 7: Veh vs $D24M^{Acq}$, $P = 0.0042$; $D24M^{Acq}$ vs $D24M^{Ext}$, $P = 0.0038$<br>Day 8: Veh vs $D24M^{Acq}$, $P = 0.0126$; $D24M^{Acq}$ vs $D24M^{Ext}$, $P = 0.0134$<br>Day 9: Veh vs $D24M^{Acq}$, $P = 0.0104$; $D24M^{Acq}$ vs $D24M^{Ext}$, $P = 0.0062$<br><br>Extinction<br>Group X Day: $F (8, 68) = 0.5042$, $P = 0.8490$<br>Group: $F (2, 17) = 25.37$, $P < 0.0001$<br><br>Day 10: Veh vs $D24M^{Ext}$, $P = 0.0049$<br>Day 11: Veh vs $D24M^{Ext}$, $P = 0.0010$<br>Day 12: Veh vs $D24M^{Acq}$, $P = 0.0037$; Veh vs $D24M^{Ext}$, $P = 0.0012$<br>Day 13: Veh vs $D24M^{Acq}$, $P = 0.0135$; Veh vs $D24M^{Ext}$, $P = 0.0029$<br>Day 10: Veh vs $D24M^{Acq}$, $P = 0.076$; Veh vs $D24M^{Ext}$, $P = 0.086$ | RM 2-way ANOVA Sidak’s |
| Fig. 6C | Intra-PBL D24M administration in fentanyl self-administration on Day 28; Active | Veh, $D24M^{Acq}$ and $D24M^{Ext}$ | Lever presses | 7, 5 and 8 mice | $F (2, 17) = 13.16$, $P = 0.0004$<br>Veh vs $D24M^{Acq}$, $P = 0.0038$<br>Veh vs $D24M^{Ext}$, $P = 0.0004$ | 1-way ANOVA Tukey’s |

| | | | | | | |
|---|---|---|---|---|---|---|
| Fig. 6D | Intra-PBL D24M administration in open field assay | Control vs D24M | Distance moved | 8 and 8 mice | $F (5, 70) = 11.01$, $P < 0.0001$<br>Veh vs D24M:<br>Day 2, $P = 0.0210$<br>Day 3, $P = 0.0024$<br>Day 4, $P = 0.0036$<br>Day 5, $P = 0.0002$ | RM 2-way ANOVA Sidak’s |
| Fig. 6E | Intra-PBL D24M administration in formalin assay | Control vs D24M | Licking duration | 8 and 8 mice | $F (7, 98) = 1.587$, $P = 0.1481$ | RM 2-way ANOVA Sidak’s |
| fig. S1A | $Oprm1^{PBL}$ cKO formalin assay | eYFP vs Cre | Licking duration | 7 and 7 mice | $F (1, 12) = 16.48$, $P = 0.0016$<br>eYFP vs Cre:<br>Phase II, $P < 0.0001$ | RM 2-way ANOVA, Sidak’s |
| fig. S1B | $Oprm1^{PBL}$ cKO CPP test | eYFP vs Cre | Time in paired chamber | 8 and 8 mice | $F (1, 14) = 7.673$, $P = 0.0150$<br>Pre vs Test:<br>eYFP, $P = 0.0003$ | RM 2-way ANOVA, Sidak’s |
| fig. S1C | $Oprm1^{PBel→CeA}$ cKO formalin assay | eYFP vs Cre | Licking duration | 7 and 7 mice | $F (1, 12) = 15.07$, $P = 0.0022$<br>eYFP vs Cre:<br>Phase II, $P < 0.0001$ | RM 2-way ANOVA, Sidak’s |
| fig. S1D | $Oprm1^{PBel→CeA}$ cKO open field assay | eYFP vs Cre | Distance moved | 7 and 10 mice | $F (5, 75) = 0.7351$, $P = 0.5995$ | RM 2-way ANOVA Sidak’s |
| fig. S1E | $Oprm1^{PBel→CeA}$ cKO food-reinforced lever-press test | eYFP vs Cre | Lever presses | 8 and 8 mice | $F (4, 30) = 0.3220$, $P = 0.8610$ | Mixed-effects model, Sidak’s |
| fig. S1F | $Oprm1^{PBel→CeA}$ cKO food-reinforced lever-press test | eYFP vs Cre | Days to reach 40 presses | 8 and 8 mice | $U = 27.50$, $P = 0.6597$ | Mann-Whitney U test, two-tailed |
| fig. S1G | $Oprm1^{PBdl→VTA}$ cKO formalin assay | eYFP vs Cre | Licking duration | 7 and 7 mice | $F (1, 12) = 1.661$, $P = 0.2217$ | RM 2-way ANOVA, Sidak’s |
| fig. S1H | $Oprm1^{PBdl→VTA}$ cKO open field assay | eYFP vs Cre | Distance moved | 7 and 7 mice | $F (5, 60) = 13.57$, $P < 0.0001$<br>eYFP vs Cre:<br>Day 1, $P = 0.0322$<br>Day 2, $P = 0.0421$<br>Day 3, $P = 0.0243$<br>Day 4, $P = 0.0447$<br>Day 5, $P = 0.0160$ | RM 2-way ANOVA Sidak’s |
| fig. S1I | $Oprm1^{PBdl→VTA}$ cKO food-reinforced lever-press assay | eYFP vs Cre | Lever presses | 8 and 8 mice | $F (4, 34) = 0.5011$, $P = 0.7351$ | Mixed-effects model, Sidak’s |
| fig. S1J | $Oprm1^{PBdl→VTA}$ cKO food-reinforced lever-press assay | eYFP vs Cre | Days to reach 40 presses | 8 and 8 mice | $U = 25$, $P = 0.4741$ | Mann-Whitney U test, two-tailed |
| fig. S2B | oEPSC quantification with CNQX perfusion | Control vs CNQX | EPSC | 4 neurons | $t = 3.670$, $df = 3$, $P = 0.0350$ | Paired t test, Two tailed |
| fig. S2C | Quantification of firing frequency with photostimulation | Pre vs Light vs Post | Firing frequency | 10 neurons | $F (1.002, 9.020) = 29.00$, $P = 0.0004$<br>Pre vs Light, $P = 0.0011$<br>Light vs Post, $P = 0.0012$ | RM 1-way ANOVA Tukey’s |
| fig. S2E | EYFP intensity in the mVTA and lVTA | mVTA vs lVTA | Fluorescence intensity | 3 mice | $t = 5.531$, $df = 2$, $P = 0.0312$ | Paired t test, Two tailed |
| fig. S2J | *ex vivo* calcium imaging of $Oprm1^{PBdl}$ neurons with synaptic blockers | No Blocker vs w/ Blocker | # of neurons | 47/6, and 60 neurons/ 6 mice | Chi-square = 2.716, $df = 2$, $P = 0.2572$ | Chi-square contingency test |
| fig. S3A | $Oprm1^{PBel→CeA}$ hM3Dq formalin assay | eYFP vs hM3Dq | Licking duration | 8 and 8 mice | $F (1, 14) = 15.88$, $P = 0.0014$<br>eYFP vs hM3Dq:<br>Phase II, $P < 0.0001$ | RM 2-way ANOVA Sidak’s |
| fig. S3B | $Oprm1^{PBel→CeA}$ hM3Dq food-reinforced lever-press assay | eYFP vs hM3Dq | Lever presses | 7 and 8 mice | $F (4, 32) = 1.746$, $P = 0.1643$ | Mixed-effects model, Sidak’s |
| fig. S3C | $Oprm1^{PBel→CeA}$ hM3Dq food-reinforced lever-press assay | eYFP vs hM3Dq | Days to reach 40 presses | 7 and 8 mice | $U = 26.50$, $P = 0.9610$ | Unpaired t test, Two tailed |
| fig. S3D | $Oprm1^{PBdl→VTA}$ hM4Di formalin assay | eYFP vs hM4Di | Licking duration | 8 and 9 mice | $F (1, 15) = 0.2914$, $P = 0.5973$ | RM 2-way ANOVA Sidak’s |
| fig. S3E | $Oprm1^{PBdl→VTA}$ hM4Di food-reinforced lever-press assay | eYFP vs hM4Di | Lever presses | 7 and 7 mice | $F (4, 39) = 0.9382$, $P = 0.4521$ | Mixed-effects model, Sidak’s |
| fig. S3F | $Oprm1^{PBdl→VTA}$ hM4Di food-reinforced lever-press assay | eYFP vs hM4Di | Days to reach 40 presses | 7 and 7 mice | $U = 21.50$, $P = 0.8980$ | Mann-Whitney U test, two-tailed |
| fig. S3H | $Oprm1^{PBdl→VTA}$ ChR2 light reinforced lever-press assay | eYFP vs ChR2 | Lever presses | 7 and 8 mice | Active: $F (8, 104) = 9.74$, $P < 0.0001$<br>eYFP vs ChR2:<br>Day2, $P = 0.0485$<br>Day 3, $P = 0.0113$<br>Day 4, $P = 0.0086$<br>Day 5, $P = 0.0049$<br>Day 6, $P = 0.0030$<br>Day 7, $P = 0.0019$<br>Day 8, $P = 0.0098$<br>Day 9, $P = 0.0059$ | RM 2-way ANOVA Sidak’s |

| | | | | | | |
|---|---|---|---|---|---|---|
| | | | | | Inactive: $F (8, 104) = 0.6565$, $P = 0.7284$ | |
| fig. S3I | $Oprm1^{\mathrm{PBdl \to VTA}}$ ChR2 light reinforced lever-press assay probe test | eYFP vs ChR2 | Lever presses | 7 and 5 mice | $F (1, 10) = 14.95$, $P = 0.0031$<br>eYFP vs ChR2:<br>Inact, $P = 0.0008$<br>Act, $P < 0.0001$ | RM 2-way ANOVA Sidak’s |
| fig. S5C | $Oprd1^{\mathrm{PBdl \to VTA}}$ cKO formalin assay | Cont vs cKO | Licking duration | 5 and 6 mice | $F(1,9) = 0.1479$, $P = 0.7095$ | RM 2-way ANOVA Sidak’s |
| fig. S5D | $Oprd1^{\mathrm{PBdl \to VTA}}$ cKO formalin assay without morphine | Cont vs cKO | Licking duration | 7 and 5 mice | Left: $F (7, 70) = 0.6515$, $P = 0.7118$<br>Right: $F (1, 10) = 0.1454$, $P = 0.7110$ | RM 2-way ANOVA Sidak’s |
| fig. S5E | $Oprd1^{\mathrm{PBdl \to VTA}}$ cKO food-reinforced lever-press assay | Cont vs cKO | Lever presses | 7 and 7 mice | $F (2.028, 16.22) = 38.64$, $P = 0.6759$ | Mixed-effects model, Sidak’s |
| fig. S5F | $Oprd1^{\mathrm{PBdl \to VTA}}$ cKO food-reinforced lever-press assay | Cont vs cKO | Days to 40 passes | 7 and 7 mice | $U = 19.50$, $P = 0.6900$ | Mann-Whitney U test, two-tailed |
| fig. S5H | $Oprm1^{\mathrm{PBL}}$::*Oprd1* cKO ($Oprm1^{Oprd1\text{-cKO}}$) formalin assay | Cont vs cKO | Licking duration | 6 and 6 mice | Left: $F (7, 70) = 1.908$, $P = 0.0812$<br>Right: $F (1, 10) = 0.7110$, $P = 0.4188$ | RM 2-way ANOVA Sidak’s |
| fig. S5I | $Oprm1^{Oprd1\text{-cKO}}$ open field assay | Cont vs cKO | Distance moved | 7 and 8 mice | $F (1, 13) = 16.98$, $P = 0.0012$<br>Veh vs Mor:<br>WT, $P < 0.0001$ | RM 2-way ANOVA Sidak’s |
| fig. S5J | $Oprm1^{Oprd1\text{-cKO}}$ fentanyl self-administration | Cont vs cKO | Lever presses | 3 and 6 mice | Active: $F (8, 56) = 63.28$, $P < 0.0001$<br>WT vs cKO:<br>Day 5, $P = 0.0081$<br>Day 6, $P = 0.0316$<br>Day 7, $P < 0.0001$<br>Day 8, $P = 0.0098$<br>Day 9, $P = 0.0035$<br><br>Inactive: $F (8, 56) = 0.7809$, $P = 0.6212$ | RM 2-way ANOVA Sidak’s |
| fig. S6B | Intra-PBL D24M administration food-reinforced lever-press assay | Veh, $\mathrm{D24M}^{\mathrm{Acq}}$ and $\mathrm{D24M}^{\mathrm{Ext}}$ | Lever presses | 7, 5 and 8 mice | $F (2, 17) = 1.471$, $P = 0.2574$ | Mixed-effects model, Sidak’s |
| fig. S6C | Intra-PBL D24M administration food-reinforced lever-press assay | Veh, $\mathrm{D24M}^{\mathrm{Acq}}$ and $\mathrm{D24M}^{\mathrm{Ext}}$ | Days to 40 passes | 7, 5 and 8 mice | $H(2) = 0.8228$, $P = 0.6946$ | Kruskal-Wallis test |
| fig. S6D | Intra-PBL D24M administration in fentanyl self-administration; Inactive | Veh, $\mathrm{D24M}^{\mathrm{Acq}}$ and $\mathrm{D24M}^{\mathrm{Ext}}$ | Lever presses | 7, 5 and 8 mice | $F (26, 221) = 2.223$, $P = 0.0010$ | RM 2-way ANOVA Sidak’s |
| fig. S6E | Intra-PBL D24M administration in fentanyl self-administration on Day 14; Inactive | Veh, $\mathrm{D24M}^{\mathrm{Acq}}$ and $\mathrm{D24M}^{\mathrm{Ext}}$ | Lever presses | 7, 5 and 8 mice | $F (2, 17) = 0.2610$, $P = 0.7733$ | 1-way ANOVA Tukey’s |
| fig. S6H | *ex vivo* calcium imaging of $Oprm1^{\mathrm{PBdl}}$ neurons with D24M | Veh vs D24M | # of neurons | 22/2, and 80 neurons/ 4 mice | Chi-square = 11.87, df = 2, $P = 0.0026$ | Chi-square contingency test |

**References**


47. S. Nardone *et al.*, A spatially-resolved transcriptional atlas of the murine dorsal pons at single-cell resolution. *Nature communications* **15**, 1966 (2024).
48. J. L. Pauli *et al.*, Molecular and anatomical characterization of parabrachial neurons and their axonal projections. *Elife* **11**, e81868 (2022).
49. F. A. Wolf, P. Angerer, F. J. Theis, SCANPY: large-scale single-cell gene expression data analysis. *Genome biology* **19**, 15 (2018).
50. W. Sun *et al.*, Spatial transcriptomics reveal neuron–astrocyte synergy in long-term memory. *Nature* **627**, 374-381 (2024).
51. I. Korsunsky *et al.*, Fast, sensitive and accurate integration of single-cell data with Harmony. *Nature methods* **16**, 1289-1296 (2019).
52. V. A. Traag, L. Waltman, N. J. Van Eck, From Louvain to Leiden: guaranteeing well-connected communities. *Scientific reports* **9**, 5233 (2019).
53. A. D. Edelstein *et al.*, Advanced methods of microscope control using μManager software. *Journal of biological methods* **1**, e10 (2014).
54. J. Schindelin *et al.*, Fiji: an open-source platform for biological-image analysis. *Nature methods* **9**, 676-682 (2012).
55. G. H. Pyeon, J.-H. Kim, J.-S. Choi, Y. S. Jo, Activation of CGRP neurons in the parabrachial nucleus suppresses addictive behavior. *Proceedings of the National Academy of Sciences* **121**, e2401929121 (2024).
